# Combining language model embeddings and evolutionary rate covariation enhances functional inference of proteins

**DOI:** 10.64898/2026.11.30.769728

**Authors:** Jae Young Choi

**Affiliations:** Department of Ecology and Evolutionary Biology, University of Kansas, Lawrence, KS 66045, USA

## Abstract

A central challenge in systems biology is understanding the function of every protein in an organism. Evolutionary rate covariation (ERC) infers functional relationships from evolutionary rates but requires orthologs from many species. Here, I tested whether protein language model embeddings could complement ERC using the embedding similarity (ES) between protein sequences. With 215 Drosophilidae and 120 mammal proteomes I compared the predictive performance of ES and ERC against curated interaction, complex, pathway, and disease reference sets. Results showed ES matched or exceeded predictive performance against ERC for four of five reference sets. Part of ES signal tracked amino acid composition but ES remained predictive even after adjusting for composition. ES and ERC were nearly uncorrelated and in cross-validated models each method added information the other lacked. In both clades combining ES and ERC into a single score outperformed the original scores on most reference sets. ES can be calculated on any species proteome and when applied to species related to *D. melanogaster*, those ES predicted nearly as well as the ES from *D. melanogaster*. Clustering analysis showed ERC and ES grouped proteins into distinct largely non-overlapping clusters with different functioning protein members. To test the predictive ability of ES it was applied to Deadlock a rapidly evolving piRNA gene and identified Rhino a known partner gene among the top 0.2% gene pairs. It also placed Deadlock with uno and a group of gonad-biased uncharacterized proteins. In sum, protein language model embeddings can complement phylogenetic methods for prioritizing candidate functional partners.

## Introduction

Advances in sequencing technology have produced genome sequences for thousands of organisms (Shendure et al. 2017). A major challenge now is understanding the functions of the genes encoded within those genomes. Genes encode proteins and high-throughput biochemical or genetic assays offer a direct way to infer the functions of all proteins in an organism (Carpenter and Sabatini 2004; Brückner et al. 2009; Venkatesan et al. 2009; Yu et al. 2011; Koch 2015). However, these experimental approaches are labor intensive and costly, limiting their application mostly to model organisms and well-studied genes (Stoeger et al. 2018).

Alternatively, computational prediction offers a powerful complement to experimental approaches for inferring protein function (Sharan et al. 2007). Most predictions rely on the “guilt by association” principle, which assumes proteins that interact or are associated with each other tend to share biological functions (Oliver 2000; Eisenberg et al. 2000). These associations are typically represented as networks of genes linked by a single type of evidence, such as physical protein–protein interactions (Arabidopsis Interactome Mapping Consortium 2011; Guruharsha et al. 2011; Luck et al. 2020), coexpression (Stuart et al. 2003), or genetic interactions (Horn et al. 2011; Costanzo et al. 2016; Horlbeck et al. 2018).

Building a network is the first step of the functional prediction and the links to build the network can be inferred from different representations of a protein across the proteome. These representations include the raw sequence, three-dimensional structure, amino acid composition, expression pattern, or evolutionary history (Lin et al. 2024). Importantly, each representation captures different aspects of a protein and methods that harness each signal can use it to infer protein function. One such approach interrogates the phylogenetic history of a protein and searches for protein pairs with shared evolutionary histories. Proteins with shared function tend to coevolve with each other and this coevolution can be detected by searching for protein pairs with phylogenetic trees that mirror each other (Goh et al. 2000; Pazos and Valencia 2001; de Juan et al. 2013). Evolutionary rate covariation (ERC) is a method that scales the mirror-tree approach to an entire proteome by normalizing each branch by the genome-wide rate and quantifies the correlation of a protein pair’s evolutionary rates across the species tree (Clark and Aquadro 2010). ERC predicts functional relationships and protein pairs with high ERC values tend to share the same pathway, physically interact with each other, are under coexpression, belong to the same protein complex, or experience similar evolutionary constraint (Clark et al. 2012; Priedigkeit et al. 2015; Little et al. 2024; Little et al. 2025). ERC predictions involving protein pairs with unknown function have been experimentally validated to share similar functions (Findlay et al. 2014; Brunette et al. 2019; Raza et al. 2019; Thorpe et al. 2024) and the method itself has been applied across a wide range of taxa (Priedigkeit et al. 2015; Raza et al. 2019; Forsythe et al. 2021; Steenwyk et al. 2022; Little et al. 2025; Hopson et al. 2026).

ERC is a powerful approach for identifying functionally related protein pairs, but it has limitations. Because ERC relies on phylogenetic history, it requires a comparative genomic dataset and is limited to proteins where orthology can be assigned unambiguously across species. This is less of an issue in animals but in plants, where ancient whole genome duplication followed by rediploidization is common (Zhao et al. 2021), paralogs can make orthology assignment ambiguous. Comparing the wrong copy across species can distort branch specific rate estimates and genes with unresolved orthology are often excluded altogether.

Recent ERC methods can accommodate gene duplication and loss (Forsythe et al. 2025; Dagilis et al. 2026), but all still depend on aligned orthologs across many species. In addition, comparing sequences from multiple species requires an alignment and alignment errors can inflate branch-specific evolutionary rates (Löytynoja and Goldman 2008; Wong et al. 2008; Markova-Raina and Petrov 2011). Rapidly evolving genes are the most affected by these limitations and are often excluded from networks built from orthology data. Yet these rapidly evolving proteins are often involved in immunity, speciation, or reproduction, which are functions of broad biological interest (Nei 2005; Kaessmann 2010; Chen et al. 2013).

A functional inference approach that represents each protein without homology search or alignment would complement established phylogenetic methods. Here, I propose utilizing protein language models (pLMs) as an alternative for the inference of protein function. pLMs adapt methods from natural language processing, where statistical models learn the semantics of human language from large bodies of text (Hirschberg and Manning 2015). A pLM tokenizes a protein sequence into individual amino acids and is trained to predict masked amino acids from their surrounding sequence context, learning a probability distribution over the amino acids at each position (Ofer et al. 2021). Trained on hundreds of millions of protein sequences pLMs learn structural and functional properties without explicit homology search or alignment (Elnaggar et al. 2021; Rives et al. 2021). These models have been used to predict protein structure (Jumper et al. 2021; Rao et al. 2021; Lin et al. 2023), functional annotation (Littmann et al. 2021; Unsal et al. 2022), and deleterious variants (Meier et al. 2021; Brandes et al. 2023).

With the success of pLMs at predicting various aspects of a protein, whether they can also be used to build functional networks is an open question. Here, a protein can be represented by its pLM embedding and the embedding similarity (ES) between two proteins can serve as a measure of their functional relatedness. ES has been used to transfer functional annotations between proteins (Littmann et al. 2021; Barrios-Núñez et al. 2024; Martínez-Redondo et al. 2025) and to predict whether paralogs share interaction partners and functions (Dennler and Ryan 2025). More recently, a language model trained on entire proteomes (ProteomeLM) was shown to capture protein–protein interactions from pLM embeddings (Malbranke et al. 2026). But whether ES between non-homologous proteins identifies functional relationships across a proteome and how it compares with or complements evolutionary signals such as ERC is unknown.

Here, I ask whether representations learned by protein language models can infer functional relationships among proteins that homology and phylogenetic methods may have missed. Comparing ES with ERC in flies and mammals, I show that the two approaches capture largely independent aspects of protein function and that combining them improves functional inference. Because embedding similarity requires only a single protein sequence, it can extend functional inference to proteins that were not possible to reliably establish orthology and estimate phylogeny based score like ERC for functional inference. I show ES and ERC can complement each other and combining both as STEER provides a powerful way to prioritize candidate functional partners for experimental studies.

## Results

### Detecting functional protein pairs using different representations

A major focus of this study was to compare two representations of proteins, evolutionary rate covariation (ERC) and embedding similarity (ES) for inferring functional relationships between proteins (Fig 1). ERC captures the correlation in branch-specific acceleration or deceleration in evolutionary rates between protein pairs (Clark and Aquadro 2010) (Fig 1a). Meanwhile ES uses a single species proteome without a species tree and estimates the similarity in embeddings between protein sequences using the per-residue embeddings from ESM-2 pLM (Lin et al. 2023) (Fig 1b). To test whether ES and ERC carry information beyond simple properties of a protein pair I compared them with three baseline representations: the correlation of their amino acid compositions, the ratio of their lengths (shorter protein length divided by longer protein length), and their sequence similarity DIAMOND bit score (Fig 1c).

**Figure 1.**
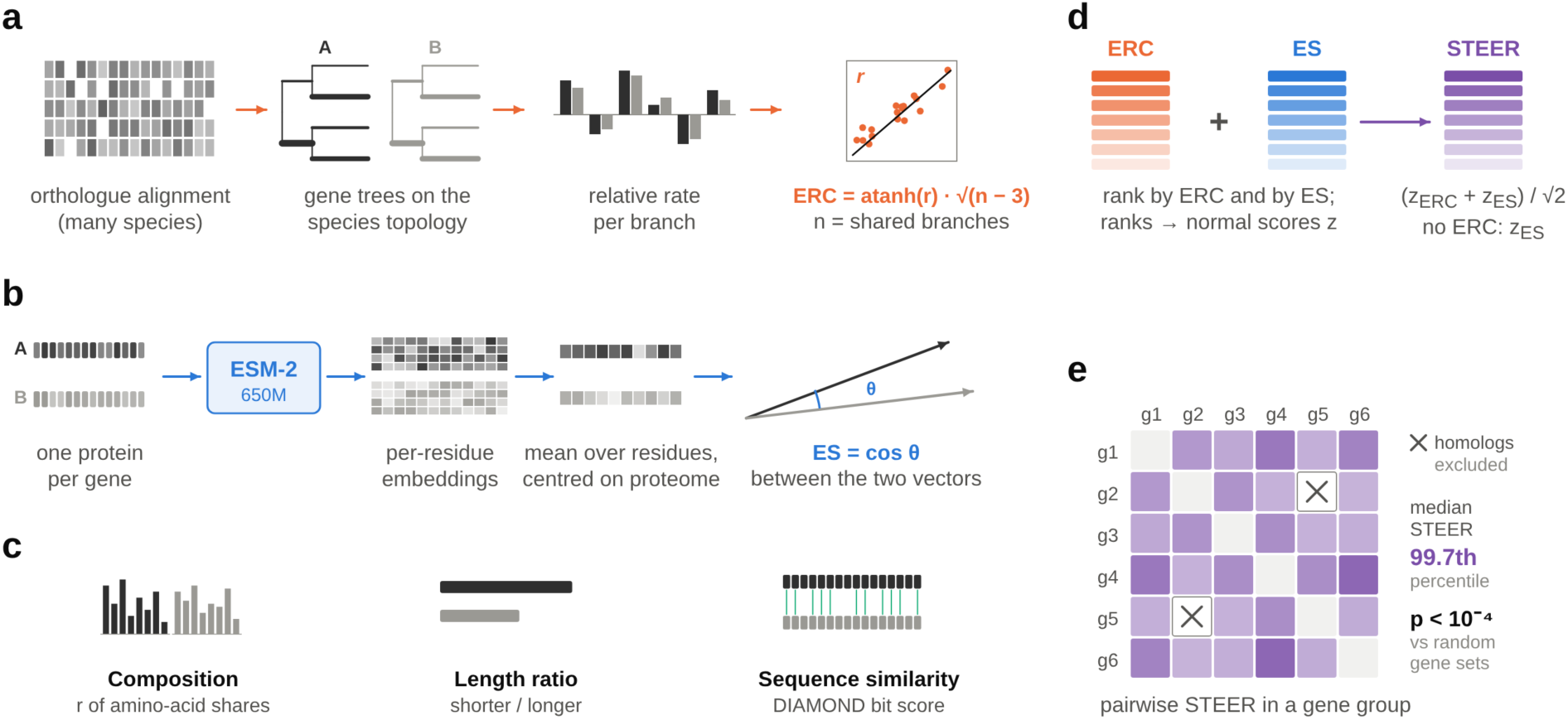
Outline of functional inference using embedding similarity (ES) and evolutionary rate covariation (ERC). The protein representations tested for predicting function: (a) ERC, (b) ES, (c) simple protein properties, and (d) STEER. (e) An example STEER matrix for a gene group.

### Comparing the functional prediction ability of ES against ERC

The protein representations were calculated using sequence data from two clades, mammals and Drosophilidae. The mammal dataset comprises the 120 species analyzed in ERC2.0 (Little et al. 2025) and the Drosophilidae dataset comprises of 215 species that were selected for the highest quality genome assemblies from Dhakad et al. (2026). To conduct a head-to-head comparison of ES and ERC, I used the sequences from the ortholog alignment data for generating the downstream matrices. For the ERC matrix I used the published Fisher-transformed ERC matrix for mammals (Little et al. 2025) and for Drosophilidae the multiple species alignment for each orthogroup was used to generate a Drosophilidae specific Fisher-transformed ERC matrix using the ERC2.0 pipeline. ES was calculated using the gap removed sequence in each orthogroup alignment (from here forth denoted as ES_OG_), taking the human sequence for the mammal dataset and *D. melanogaster* sequence for the Drosophilidae dataset. This resulted in a total of 17,933 genes analyzed for mammals and 10,911 genes analyzed for Drosophilidae.

I first utilized protein pairs identified in the STRING database as positive interactions and calculated the power using Receiver Operating Characteristic Area Under the Curve (ROC-AUC) statistics for each representation method. Protein pairs that were previously identified as paralogs, shared Pfam domain, or had detectable sequence similarity (i.e. DIAMOND e-value ≤ 1e-5) were excluded since these are likely to share functionality through homology and inflate power. Results showed for the STRING data ES_OG_ had slightly higher AUC compared to ERC (Fig 2) for both Drosophilidae (ES_OG_ = 0.666 versus ERC = 0.659) and mammal data (ES_OG_ = 0.611 versus ERC = 0.608). Between the two datasets, both ES_OG_ and ERC performed better in Drosophilidae than in mammals. For ERC this may reflect the greater sequence divergence among the Drosophilidae species, but because ES_OG_ also showed increased power in Drosophilidae the reference set annotation may also be contributing to the differences. Among the simple protein properties, sequence similarity had almost no power as AUC was 0.5 for both Drosophilidae and mammal data, likely because detectable sequence similarity had been excluded in this analysis. Meanwhile length ratio had very low power (Drosophilidae = 0.564 and mammal = 0.525) but surprisingly composition similarity had similar power to ES and ERC (Drosophilidae = 0.656 and mammal = 0.599). This suggested simple amino acid content can carry predictive power comparable to more advanced representations such as ES and ERC.

**Figure 2.**
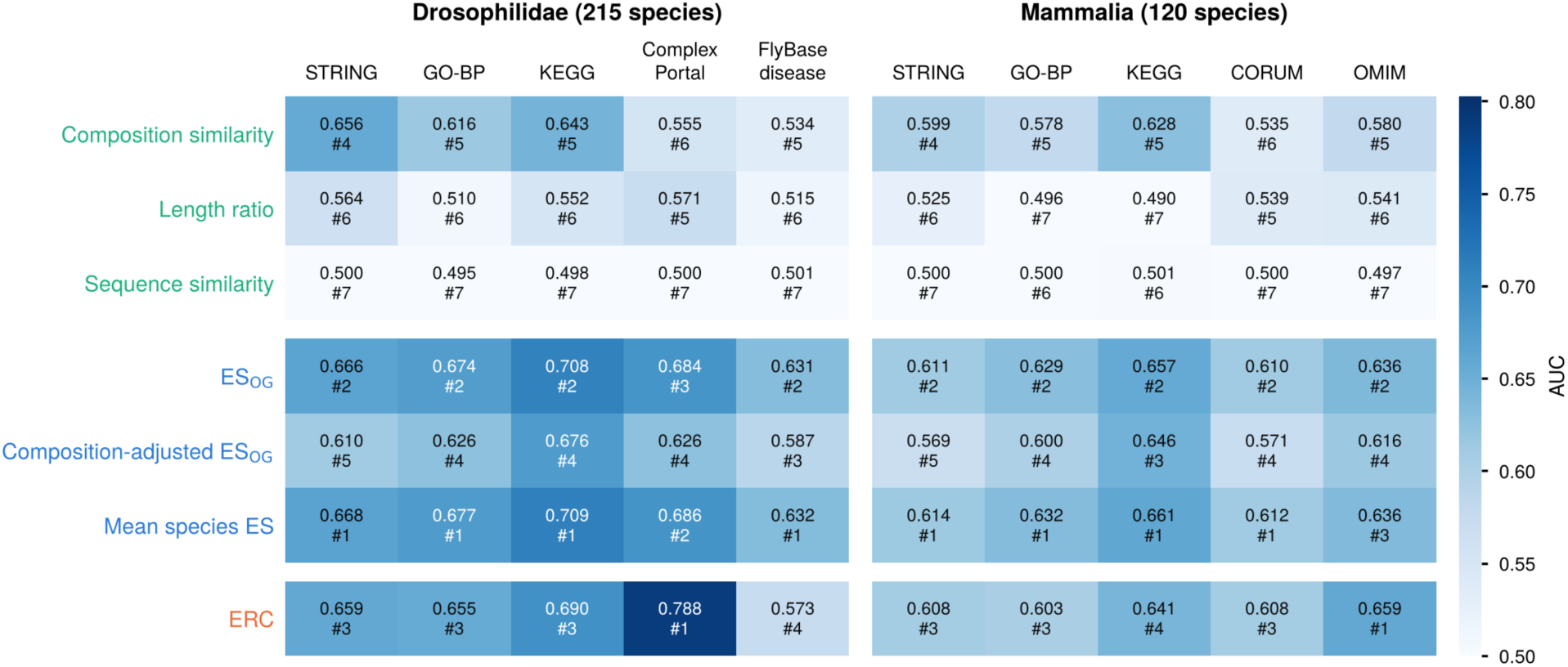
The ability of each representation in recovering functionally related protein pairs. Cells show AUC and the rank of each representation. Homologous protein pairs were removed from each reference set. Results are shown for Drosophilidae (left) and mammals (right).

To test whether ES had signals beyond the simple compositional characteristics of a protein, I calculated a composition-adjusted ES_OG_ by taking each protein’s mean embedding and regressing it on the amino acid composition and protein length. The residuals were used for calculating cosine similarity to represent the composition-adjusted ES_OG_ between protein pairs. Results showed a drop in AUC between ES_OG_ and composition-adjusted ES_OG_, specifically in Drosophilidae it reduced by 0.056 and in mammals it reduced by 0.042 (Fig 2). This indicated part of the signals picked up by ES_OG_ were driven by composition similarity. Nevertheless, composition-adjusted ES_OG_ remained well above chance (Drosophilidae AUC = 0.610 and mammal AUC = 0.569) and was nearly uncorrelated with composition similarity (Spearman ρ = 0.02; Fig S1), indicating ES_OG_ also carried signals beyond amino acid composition. Because ES can be calculated for each species I also tested whether pooling across species ES would improve power. For each gene, I averaged the mean embeddings of all species in its orthogroup and took the cosine similarity between these species averaged embeddings (mean species ES; Fig 2). Mean species ES gave only a minor gain in AUC over ES_OG_ (Drosophilidae 0.668 versus 0.666; mammals 0.614 versus 0.611). The two were almost identical (Spearman ρ = 0.99 over gene pairs, Fig S1) so mean species ES was not included for further analysis.

I then tested whether genes belonging to the same functional group could be detected using each protein representation. The reference gene group sets were identified using gene ontology biological processes (GO-BP) and Kyoto Encyclopedia of Genes and Genomes (KEGG). I also tested whether each protein representation could detect members of the same protein complex using Complex Portal for Drosophilidae and the comprehensive resource of mammalian protein complexes (CORUM) for mammals. In addition, because a previous study found that genes involved in the same disease have correlated evolutionary rates (Priedigkeit et al. 2015), I used FlyBase disease models and Online Mendelian Inheritance in Man (OMIM) to test if proteins involved in the same disease etiology could be detected using ES. The predictive performance of ES and ERC were evaluated on the gene set using a neighbor voting method that conducts cross-validation task on training and hidden folds of a data (Ballouz et al. 2017). Results for GO-BP and KEGG were similar to those for STRING, where ES_OG_ had slightly higher AUC than ERC in both clades (Fig 2). In contrast, ERC had higher AUC than ES_OG_ for co-complex pairs in Drosophilidae (Complex Portal; 0.788 versus 0.684), meanwhile ERC and ES_OG_ were similar for the mammal CORUM complexes (ES_OG_ = 0.610 versus ERC = 0.608). For disease gene groups ES_OG_ performed better than ERC for the FlyBase disease models (0.631 versus 0.573), but for OMIM disease groups in mammals ERC performed better compared to ES_OG_ (0.659 versus 0.636).

Across the reference sets, ES_OG_ ranked above ERC for 4 of the 5 reference sets in the Drosophilidae data (the exception was Complex Portal), and for 4 of the 5 in the mammal data (the exception was OMIM). Length ratio and sequence similarity performed poorly throughout, whereas composition similarity approached ES and ERC on STRING but was weaker for the gene sets and complexes. I repeated the analysis to include all gene pairs, mainly to include the homologous gene pairs (Fig S2). Results showed AUC values increased for all protein representations, indicating simple homology can predict functionally interacting protein pairs.

The increase was largest for sequence similarity (e.g. mammal KEGG, 0.818 with all pairs versus 0.501 without homologous pairs) and smallest for ERC (at most 0.033). With all pairs, ES_OG_ ranked above ERC for 9 of the 10 reference sets (all but Complex Portal) and its lead widened, indicating part of its advantage comes from homologous pairs.

I repeated the gene set test using an elastic-net logistic regression to predict membership in each GO-BP, KEGG or OMIM gene set from a score’s gene-by-gene matrix. For mammal ERC the AUCs for GO-BP was 0.698 and KEGG was 0.753. These values were close to the values estimated previously for GO-BP and KEGG (0.70 and 0.77) in the ERC2.0 study (Little et al. 2025). For ES_OG_ it had higher AUC than ERC for every gene set collection in both clades (e.g. KEGG, 0.932 versus 0.792 in Drosophilidae and 0.915 versus 0.753 in mammals; Fig S3).

### ES and ERC detect distinct classes of functionally interacting gene pairs

While ES had higher AUC than ERC, the AUC alone does not show whether a score carries information the others lack. I then tested whether ES and ERC were detecting the same or different protein pairs. Comparing the ES and ERC scores of each protein pair (Fig S1), the scores were not correlated with each other (ρ = 0.06 over random pairs and 0.14 among STRING partners in Drosophilidae, and 0.04 and 0.12 in mammals) suggesting ERC and ES_OG_ were detecting largely independent signals. ES_OG_ and composition-adjusted ES_OG_ were strongly related (ρ = 0.64 over random pairs and 0.75 among partners in Drosophilidae), and ES_OG_ correlated modestly with composition (0.22 and 0.34).

To investigate the gain in prediction by each representation I conducted a cross-validated AUC analysis using STRING partner pairs. Hierarchical model building was conducted by first calculating a baseline cross-validated AUC using length ratio and sequence similarity, both of which had little predictive ability for function (Fig 2) and then measuring the change in cross-validated AUC after adding a protein representation to the baseline. Results showed the gain was similar for composition similarity, ES, and ERC for the Drosophilidae (+0.098, +0.102, and +0.097) and mammal (+0.083, +0.086, and +0.087) data (Fig 3a). The smallest gain was observed for the composition-adjusted ES_OG_ suggesting a portion of the embeddings carried over signals relating to amino acid composition. I next used a baseline that included ERC to test the additional gain in prediction made by ES_OG_. Results showed ES_OG_ added to the prediction even when ERC was already in the model (Drosophilidae +0.047 and mammals +0.034, Fig 3b), as did composition similarity (+0.050 and +0.037) but composition adjusted ES_OG_ added less (+0.018 and +0.013). Thus consistent with their low correlation (Fig S1), ES_OG_ and ERC each carried information that the other lacked.

**Figure 3.**
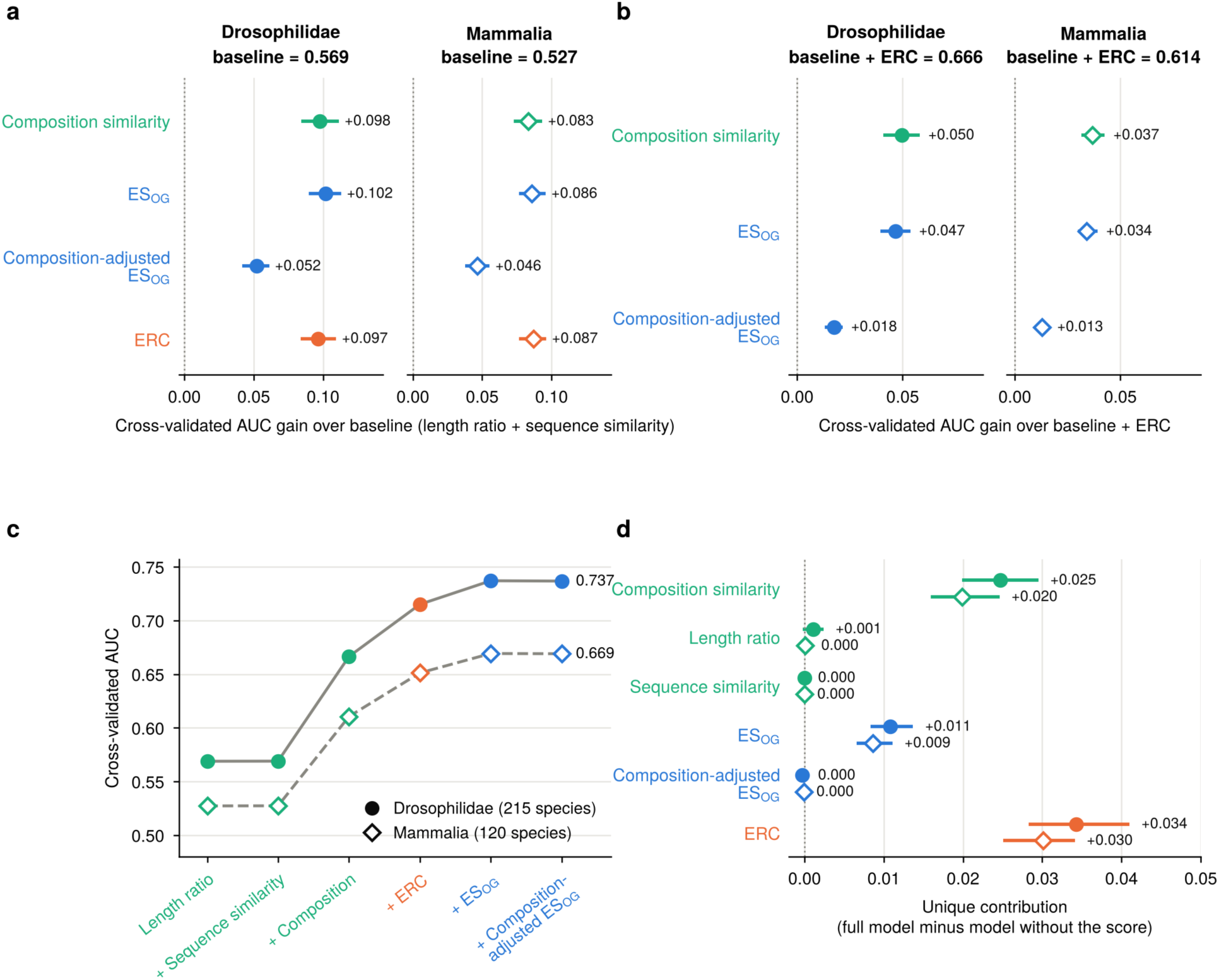
Predictive performance of ES_OG_ and ERC. Prediction was assessed using a logistic regression model with STRING partners (combined score > 700) as positive interactions and fitting rank-scaled scores of each protein representation. Homologous pairs are removed from comparison. (a) Gain in cross-validated AUC when each representation is added to a baseline model of length ratio and sequence similarity. (b) Gain in cross-validated AUC when each representation is added to a baseline that consists of length ratio, sequence similarity, and ERC. (c) Cross-validated AUC after sequential addition of each representation. (d) Unique contribution of each representation. Cross-validated AUC of the full model minus that of the full model without the representation (leave one covariate out). Bars are 95% intervals from 200 gene-level bootstrap draws. Filled circles represent Drosophilidae (215 species) and open diamonds represent mammal (120 species) results. Green data points are simple protein properties, blue points relate to ES, and orange points to ERC.

Next, I added the representations one at a time to follow how the predictive accuracy accumulated (Fig 3c). From the baseline of length ratio and sequence similarity (cross-validated AUC 0.569 in Drosophilidae and 0.527 in mammals), composition similarity raised the AUC to 0.667 and 0.611, ERC to 0.715 and 0.651, and ES_OG_ to 0.737 and 0.669, whereas composition-adjusted ES_OG_ added nothing further. The order of addition did not change these conclusions since when both ES scores were added before ERC, ERC still raised the AUC by 0.034 in Drosophilidae and 0.030 in mammals (Fig S4). Lastly, a leave-one-covariate-out analysis measured the unique contribution of each representation as the drop in cross-validated AUC when it was removed from the full model (Fig 3d). Results showed ERC had the largest unique contribution (Drosophilidae +0.034 and mammals +0.030), followed by composition similarity (+0.025 and +0.020) and ES_OG_ (+0.011 and +0.009), whereas length ratio, sequence similarity and composition-adjusted ES_OG_ contributed almost nothing once the other representations were included. Composition-adjusted ES_OG_ added nothing in the full model because its information was already captured by ES_OG_ and composition similarity together. These results did not depend on removing homologous pairs since with all gene pairs included, the unique contributions were nearly unchanged (Fig S5; ERC +0.032 and +0.027, composition similarity +0.024 and +0.019, ES_OG_ +0.011 and +0.008 in Drosophilidae and mammals).

### Stacking embedding similarity and evolutionary rate (STEER) improves functional prediction

In previous analysis of this study I estimated ES scores using the same dataset used for ERC for an appropriate comparison. But ES can be calculated for any protein sequence. In Drosophilidae 22% of the protein-coding genes (3,042 of 13,953) and in mammals 8% (1,498 of 19,279) were not analyzed because they lacked an ortholog or a reliable alignment. Hence I recalculated the ES scores for all proteome wide protein sequences (ES_P_) and compared the functional predictive accuracy. In addition, since my analysis showed ES_OG_ and ERC can complement each other for functional prediction, I hypothesized a combined embedding and evolutionary rate score could further enhance the prediction of functionally interacting protein pairs. A combined score was estimated through Stacking Embedding Similarity with Evolutionary Rate (STEER) for every protein pair (Fig 1d). This involved using Stouffer’s method (Stouffer et al. 1949) to pool rank-based normalized scores of ERC and ES_P_ scores.

Because ES_P_ needs only a single protein sequence it scored every protein coding gene, resulting in 13,953 genes in *D. melanogaster* of which there were ERC scores for 10,911 genes with an orthogroup. In human there were 19,279 genes with ES_P_ score of which ERC2.0 scored 18,958 (Fig 4a). Since ERC has no scores for pairs involving the genes it cannot score, these pairs were given the median ERC value when ERC alone was evaluated. STEER needs no such fill-in since for these pairs it equals the ES_P_ value (Materials and methods). Across the proteome, ES_P_ had higher AUC than ERC for every reference set except Complex Portal in Drosophilidae (0.692 versus 0.699) and OMIM in mammals (0.665 versus 0.678) (Fig 4b, c). STEER improved on both scores for most reference sets. In Drosophilidae, the AUC for STRING rose from 0.625 (ERC) and 0.684 (ES_P_) to 0.710 (STEER), and for KEGG from 0.657 and 0.778 to 0.808. In mammals, the AUC for STRING rose from ERC = 0.599 and ES_P_ = 0.633 to STEER = 0.659, and for OMIM where ERC outperformed ES_P_ STEER reached AUC of 0.728. The exceptions were the high-throughput screens FlyBi, BioPlex, and HuRI, where STEER did not exceed ES_P_ and all scores were low (AUC ≤ 0.57). Removing homologous pairs lowered the AUC of ES_P_ more than that of ERC, consistent with part of the ES signal coming from homology (Fig S6). But STEER remained the best score for every reference set except the two-hybrid screens (Fig S6). The genes that only ES_P_ could score contributed 22–36% of the known partner pairs in each Drosophilidae reference set (Fig S7a), and ES_P_ ranked these pairs nearly as well as pairs of orthogroup genes (STRING AUC 0.651 versus 0.672; Fig S7b, c). For the orthogroup genes, ES_P_ and ES_OG_ were closely correlated (Pearson *r* = 0.948) and ES_P_ had slightly higher AUC (STRING 0.672 versus 0.662 on the same pairs; Fig S8).

**Figure 4.**
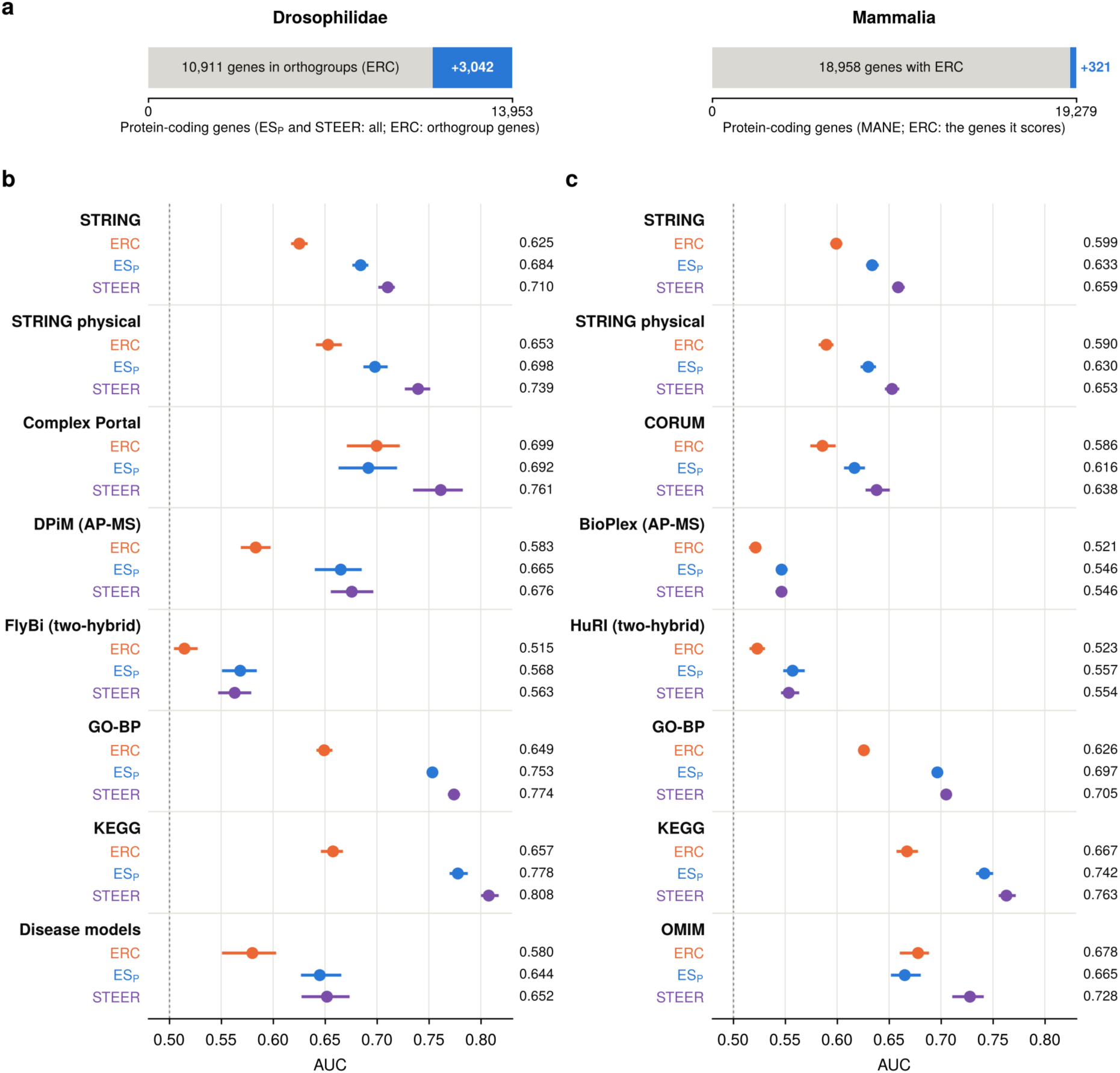
The inclusion of all genes for functional prediction. (a) Gene coverage in Drosophilidae and mammals. The AUC of ERC, ES_P_, and STEER on predicting STRING pairs using every protein coding gene for (b) Drosophilidae and (c) mammal dataset. All gene pairs are included (homologous pairs removed in Fig S6). Reference sets of gene pairs are scored by ROC-AUC and gene sets by the mean neighbor-voting AUC over gene sets. Bars are 95% intervals from gene-level bootstrap draws.

### Clustering identifies unique functional groupings for ERC, ES, and STEER

I then focused on Drosophilidae data to ask what functional modules were clustered by the three scores. A network was built using the 500,000 highest-scoring gene pairs after removing homologous pairs and clustered with the Markov cluster algorithm. The ERC network spanned 10,380 genes and gave 33 clusters of at least 10 genes with a total of 3,484 genes. The ES_P_ network was concentrated on fewer genes (7,268) but gave 79 clusters containing 5,082 genes. The STEER network spanned 11,577 genes and gave 96 clusters containing 4,722 genes (Fig 5a). ERC formed fewer clusters even though its edges were more often STRING partners (1.1% of edges against 0.5% for ES_P_). ERC network linked nearly every gene it could score into a single component with evenly spread edges and the Markov cluster algorithm placed only a third of these genes in clusters of at least 10 genes. ES_P_ edges, in contrast, were concentrated in tightly connected groups of genes (139 components). At least one GO-BP or KEGG term was enriched (FDR < 0.05) in 39% of ERC clusters, 63% of ES_P_ clusters, and 53% of STEER clusters (Fig 5b). Gene pairs within clusters were STRING partners 2.5, 2.8 and 2.5 times as often as random pairs of clustered genes (Fig 5c).

**Figure 5.**
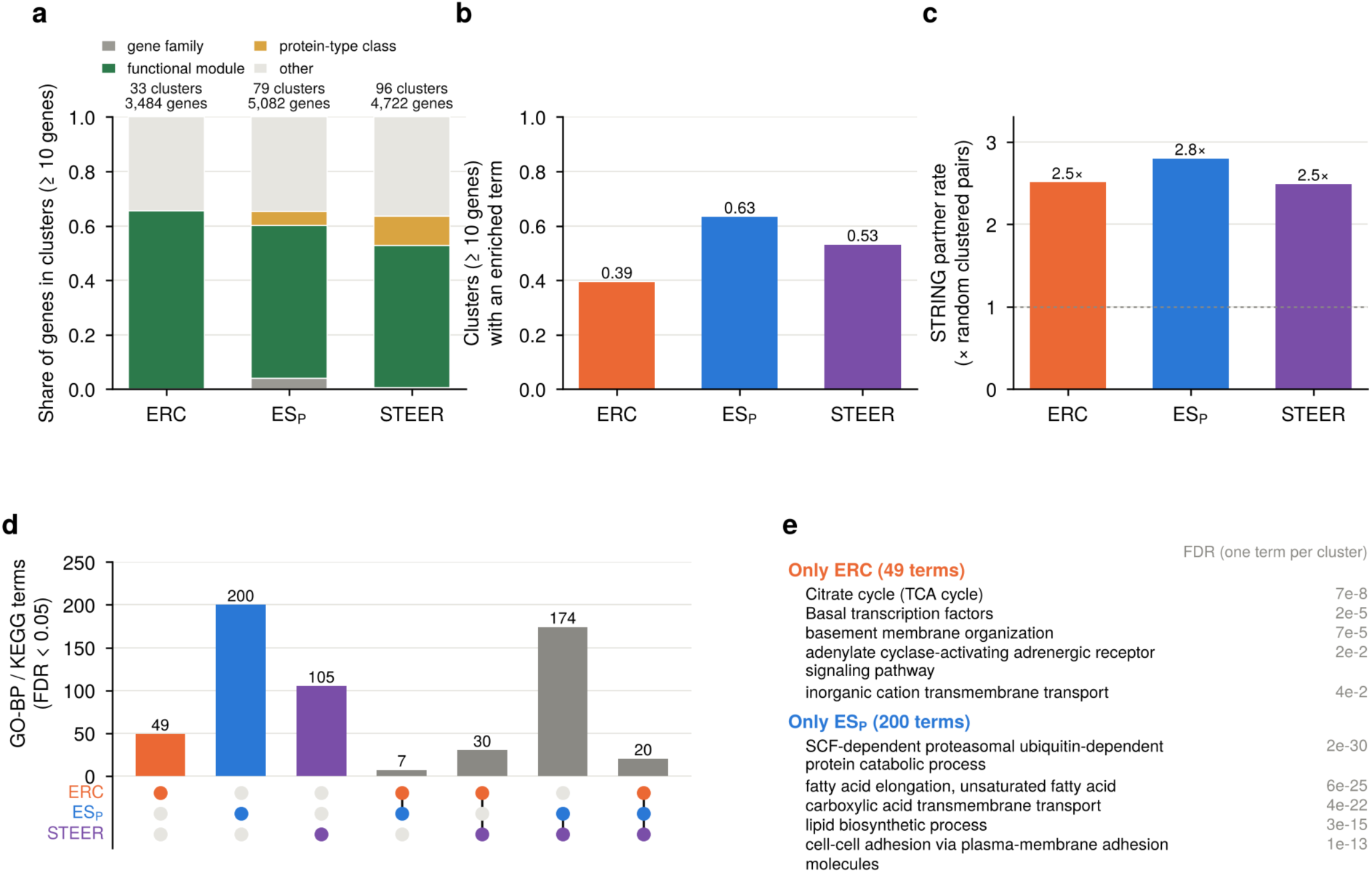
Clusters identified by ERC, ES_P_ and STEER. Clustering analysis was done using the 500,000 highest scoring *D. melanogaster* gene pairs. Clusters with at least 10 genes are shown. (a) Share of clustered genes in each cluster type. Each cluster was assigned one of four types. Gene family: if at least half of its gene pairs are homologous, functional module: if it is enriched for a GO-BP or KEGG term and its genes are STRING partners at least twice as often as random pairs of clustered genes, protein-type class: the median composition similarity of its gene pairs (Pearson correlation of the 20 amino acid shares) exceeds that of 90% of random gene pairs in the network, otherwise other. Numbers above the bars give the clusters and genes. (b) Share of clusters with at least one enriched GO-BP or KEGG term (FDR < 0.05). (c) Rate of STRING partners among pairs within clusters relative to random pairs of clustered genes (dashed line is for no enrichment). (d) Upset plot showing shared GO-BP and KEGG terms. (e) The most strongly enriched terms found only by ERC or only by ES_P_.

I assigned each cluster one of four types: gene family, functional module, protein-type class or other (Fig 5a; Materials and methods). For all three scores, functional modules were the largest category, holding 66% of the genes clustered by ERC, 56% of those clustered by ES_P_, and 52% of those clustered by STEER. About a third of the clustered genes were in clusters classed as other (35%, 35% and 36%). Gene families and protein-type classes appeared only for ES_P_ and STEER, 4% and 0.5% of their clustered genes were in gene families, and 5% and 11% in protein-type classes (Fig 5a). The absence of both types for ERC likely reflects that ERC is computed from rates of evolution rather than from the sequences themselves. No ERC cluster had more than 4% homologous gene pairs among its members, and only one cluster was compositionally alike. In contrast, many ES_P_ clusters met more than one criterion. Seven of the 10 ES_P_ gene families were also compositionally alike and 26 ES_P_ clusters were both functional modules and compositionally alike. For STEER, 13 clusters met both criteria. Composition shaped the ES_P_ clusters far more than the share of protein-type classes alone suggests, and combining ES_P_ with ERC in STEER reduced its influence.

The clusters of ERC overlapped little with those of the other two scores. The adjusted Rand index was 0.03 between ERC and ES_P_ and 0.09 between ERC and STEER, compared with 0.51 between ES_P_ and STEER (Fig S9d). Of the 106 terms enriched in ERC clusters, only 27 were also found by ES_P_, while 200 terms were found only by ES_P_ (Fig 5d). Terms found only by ERC included the citrate cycle, basal transcription factors and basement membrane organization. Terms found only by ES_P_ included SCF-dependent proteasomal protein catabolism, fatty acid elongation, carboxylic acid transmembrane transport and lipid biosynthesis (Fig 5e). STEER recovered 50 of the terms found by ERC and 194 of those found by ES_P_, and added 105 terms of its own. A network built from mutual ranks, in which two genes are linked only when each is among the other’s top 1% of partners gave the same picture (Fig S9).

### ES is conserved across Drosophilidae species

Since ES can be calculated on any proteome I recomputed ES from the orthologous proteins of 11 species spanning the Drosophilidae phylogeny and compared the scores against the *D. melanogaster* reference sets. The species ranged from *D. simulans* (2.4 million years since the split from *D. melanogaster*) to *Scaptodrosophila lebanonensis* (55 million years since the split). The comparison used 6,944 genes with an ortholog in every species and homologous pairs removed. Median protein identity to *D. melanogaster* fell from 98.7% in *D. simulans* to 81.7% in *S. lebanonensis*. Using STRING partners identified in *D. melanogaster* as reference, ES from every species predicted STRING partners nearly as well as ES from *D. melanogaster* (AUC 0.661–0.672, against 0.672) and remained above ERC on the same gene pairs (0.656) (Fig 6a). The change in AUC grew with divergence but was at most 0.011 for any reference set (Fig 6b). ES from the most distant species *S. lebanonensis* lost 0.011 AUC for STRING (95% interval 0.009–0.013) and 0.008 for STRING physical links, but it gained 0.008 for KEGG (0.005–0.011), gained 0.002 for GO-BP, and its AUC for Complex Portal did not change detectably (Fig 6b; Fig S10a–d). For STRING physical links and Complex Portal, ERC remained higher on these genes than ES from any species including *D. melanogaster* (Fig S10a, b).

**Figure 6.**
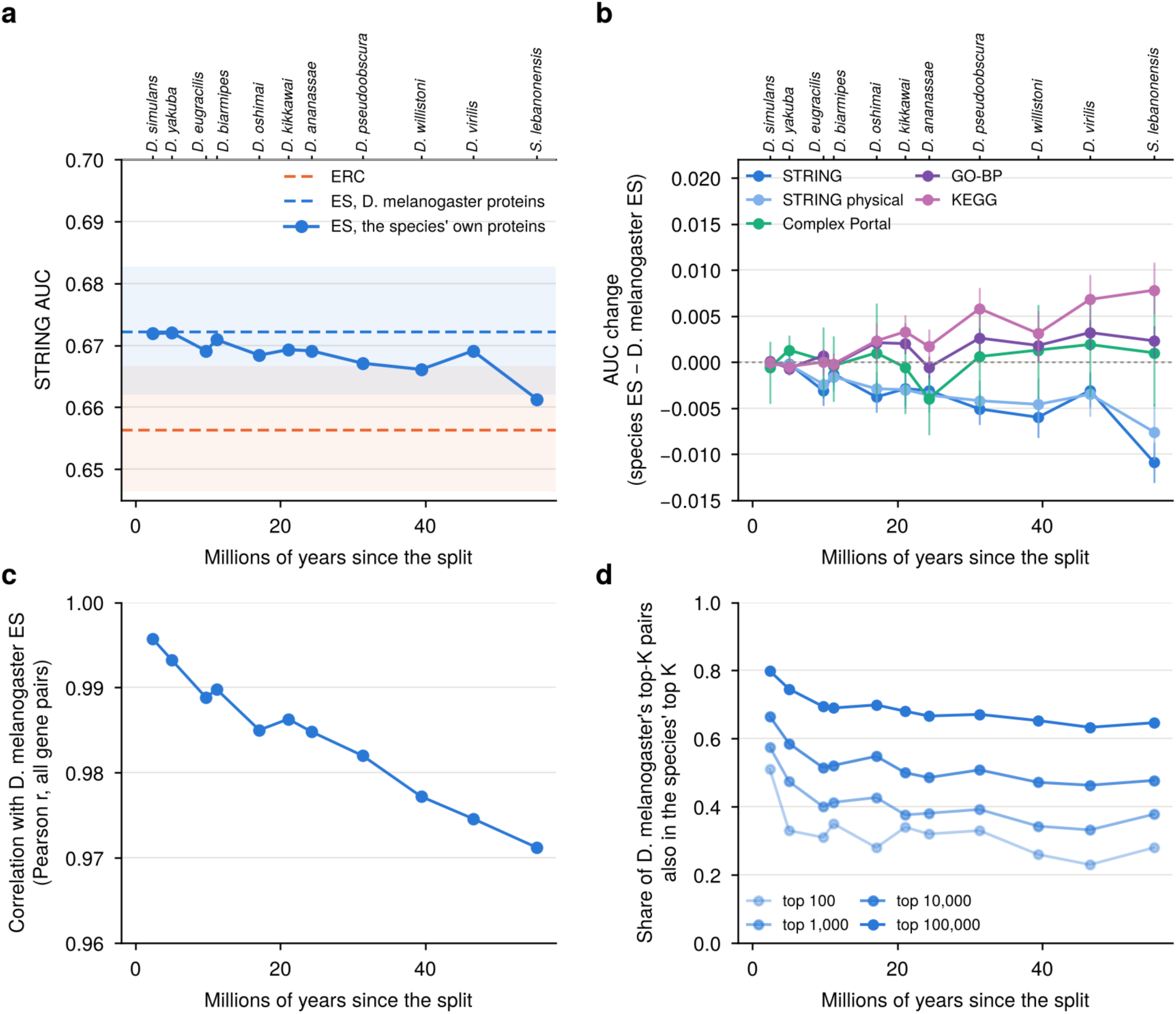
ES computed from other species’ own proteins. (a) STRING AUC of ES from each species’ proteins against *D. melanogaster*. Dashed lines show the AUC of ES from *D. melanogaster* proteins and of ERC on the same gene pairs, and shading indicates the 95% gene-bootstrap intervals. (b) Change in AUC. Species ES minus *D. melanogaster* ES for five reference sets (bars represent 95% gene-bootstrap intervals). (c) Correlation between each species’ ES and *D. melanogaster* ES over all gene pairs. (d) Share of *D. melanogaster* top pairs that are also among the species’ top pairs.

Across all gene pairs, the correlation between each species’ ES and *D. melanogaster* ES declined steadily with divergence but stayed above 0.97, from 0.996 in *D. simulans* to 0.971 in *S. lebanonensis* (Fig 6c). Of *D. melanogaster*’s top 100,000 pairs, 80% were also among the top 100,000 in *D. simulans* and 65% in *S. lebanonensis*. For the top 100 pairs the shares were 51% and 28% (Fig 6d). Most of this turnover occurred within the first 10 million years after which the overlap changed little.

### ES links Deadlock and uno to a group of gonad-biased proteins

To test whether ES can suggest partners for proteins that phylogenetic methods cannot score, I focused on Deadlock (del). Deadlock is essential for germline development (Wehr et al. 2006) and is a core component of the Rhino–Deadlock–Cutoff (RDC) complex for piRNA synthesis (Mohn et al. 2014). Despite this conserved role, Deadlock is among the most rapidly evolving proteins of the piRNA pathway (Parhad et al. 2017), potentially due to an evolutionary arms race with transposons (Vermaak et al. 2005; Simkin et al. 2013). Reflecting its rapid evolution Deadlock lacked the orthologs ERC requires and had no ERC scores, making it a good test of whether ES can suggest its partners. Initially, I searched across the proteome to find the protein with the highest ES with Deadlock and interestingly Rhino, which is a binding partner of Deadlock (Parhad et al. 2017; Yu et al. 2018), had an ES_P_ of 0.826 that places it in the top 0.21% of the 97.3 million gene pairs. But the highest-scoring partner of Deadlock that has also been functionally studied was uno (ES_P_ = 0.94, top 0.01% of gene pairs). The two proteins share no sequence similarity detectable by DIAMOND and no identifiable Pfam domain. The protein uno is required for homolog conjunction in *Drosophila* male meiosis (Weber et al. 2020). Like Deadlock, uno has no annotated protein domains although its C-terminal region resembles the cohesin subunit α-kleisin (Kabakci et al. 2022). Recognizable orthologs exist in higher dipterans (Weber et al. 2020) and uno had ERC scores in the Drosophilidae dataset. But nothing known about either protein predicts that a male meiosis factor (i.e. uno) and a piRNA synthesis factor (i.e. Deadlock) would interact functionally.

I further examined the ES signal between Deadlock and uno by first analyzing the distribution of signals that generated the ES between uno and Deadlock by calculating the relative contribution of each residue to the ES of the pair (Fig 7a). Results showed the ES signal was spread along both proteins rather than concentrated in one region, which was also observed for every pair of residue blocks (Fig S11a). The one region of del that contributed less was a stretch near its C terminus (about residues 745–905 of 981), which made up 16% of the protein but 8% of the ES. Shuffling the residues while keeping each protein’s composition left the median ES between 0.87 and 0.95 regardless of the shuffling scheme (Fig 7b). The similarity therefore reflected properties of the whole sequence rather than a specific motif or interface. Consistent with this result the composition similarity of the pair was at the 98th percentile of all gene pairs. Across the proteome, the gene uno belonged to a larger group of 33 other genes that had ES_P_ ≥ 0.9 with Deadlock (Fig 7d). The median ES among the 595 pairs of this 35 gene group (0.90) far exceeded that of random gene sets matched by each gene’s median proteome wide ES (median ES = 0.26) or when the genes were randomly drawn uniformly (median ES = −0.01) (*p* < 10⁻⁴ for both; Fig S11b).

**Figure 7.**
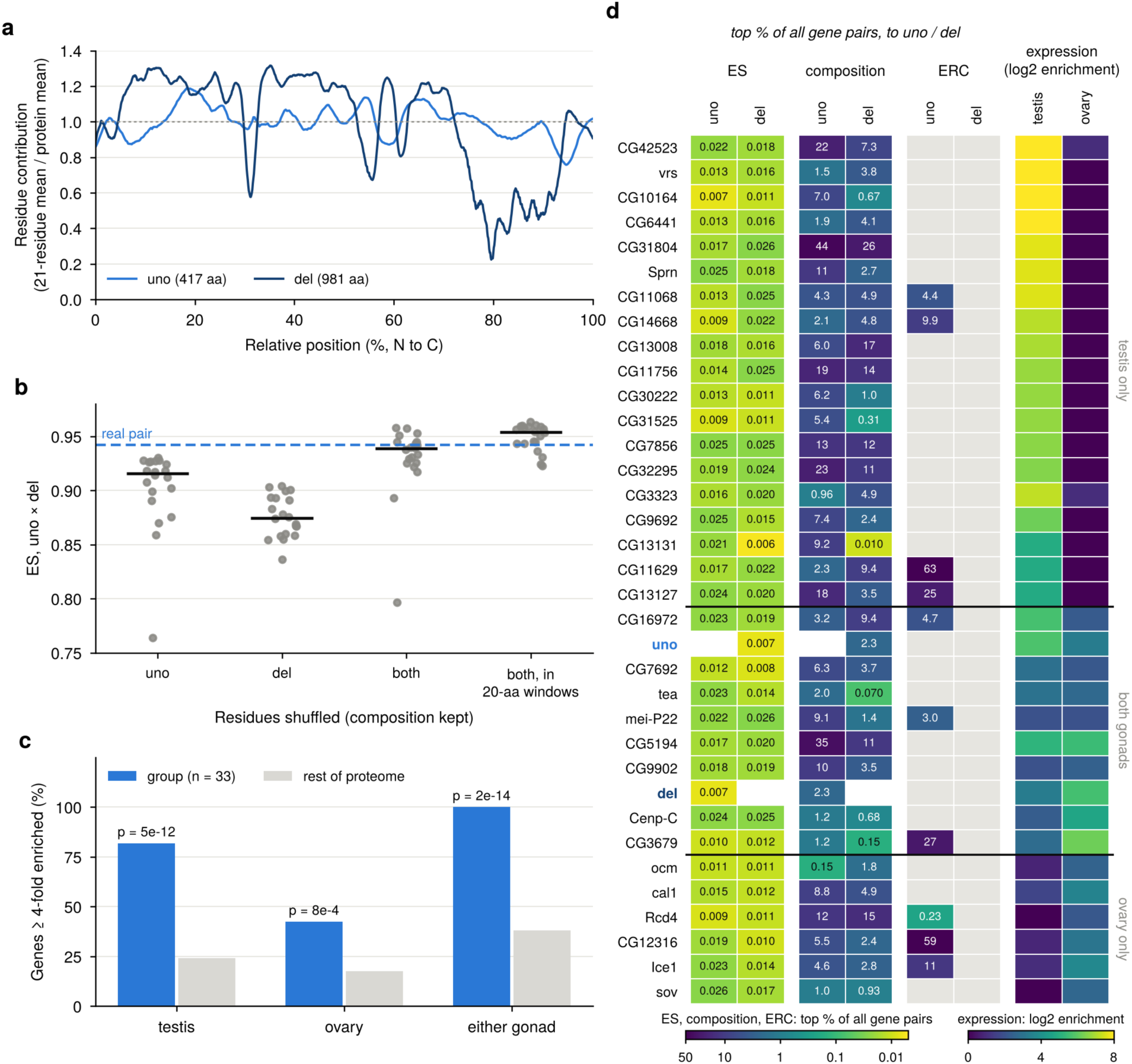
ES identifies candidate partners of deadlock (del) and uno. (a) Residue contribution to the ES of del and uno is shown along the N to C terminus (as a percentage of its length). Lines are smoothed centering on a single residue with 10 amino acids up and downstream (i.e. running means over 21 residues). (b) ES of uno and del after shuffling the residues of uno, del, both, or both but shuffling in only 20 residue windows. Black lines indicate the median ES of each shuffle and dashed line shows ES of the real pair. (c) Share of genes enriched at least 4-fold in testis, ovary, or either gonad (FlyAtlas2) in the group with high ES with del compared to the rest of the proteome. Differences were tested with Fisher’s exact test. (d) The 33 genes with ES_P_ ≥ 0.9 to both del and uno. Genes are displayed in order of their tissue bias gene expression status. Heatmaps give each gene’s ES, composition similarity, and ERC to uno and del labeled in top percentile (grey, no ERC value). The testis and ovary expression enrichment are shown with log2 scale.

Among the 33 genes several members have known roles in the germline or for chromosome biology. The gene mei-P22 is required for the initiation of meiotic recombination (Liu et al. 2002), cal1 loads the centromeric histone CENP-A into the chromatin (Rosin and Mellone 2016), Cenp-C is required for the assembly of the centromere (Carty et al. 2021), tea is part of the complex that caps and protects telomeres (Zhang et al. 2016), and sov stabilizes heterochromatin and silences transposons in the ovary (Benner et al. 2019). 23 out of the 33 genes were uncharacterized genes (known only by their CG annotation number), but the high ES with other germline proteins suggested these uncharacterized genes had functions relating to the germline. I tested this hypothesis by investigating the expression bias of all 33 genes and result showed significant enrichment for high expression (greater than four fold) in the testis or ovary (Fig 7c). Especially in the testis, 82% of the gene group were testis-biased compared to 24% in the rest of the proteome (Fisher’s exact test *p* = 5 × 10⁻¹²) (Fig 7c). ES thus places uno and Deadlock in a set of gonad-biased proteins and the elevated composition similarity suggested the ES was potentially driven by shared sequence characters. Gonad-biased genes in *D. melanogaster* encode proteins with a higher share of residues in random coil than unbiased genes (Whittle and Extavour 2026), so a shared disorder-rich composition may be one reason testis and ovary biased genes were being clustered by ES.

## Discussion

This study aimed to compare the embeddings from protein language model with evolutionary rate covariation for the inference of protein function. I discovered ES and ERC captured largely independent signals of protein function and combining the two scores together as STEER improved the predictive performance for inferring the function of protein pairs. Initially, ES and ERC were independently tested using Drosophilidae and mammal datasets, and in both clades ES matched or exceeded ERC for four of the five reference sets. The exceptions were observed for ERC having higher power compared to ES for fly protein complexes (Complex Portal AUC 0.788 against 0.684) and human disease genes (OMIM 0.659 against 0.636). ES and ERC were uncorrelated (ρ = 0.06 in Drosophilidae) with each other and each score added information the other lacked in cross-validated models. Adding ES to a model with amino acid composition and ERC raised the AUC for STRING from 0.715 to 0.737 in Drosophilidae and from 0.651 to 0.669 in mammals. Combining ES and ERC into STEER further improved the predictive performance, for example raising the AUC for fly KEGG pathways to 0.808 from 0.657 of ERC and 0.778 of ES. ES and ERC also differed in the organization of the proteome, especially relating to the amino acid composition of the protein. Only one of the 33 ERC clusters was compositionally alike whereas many ES clusters grouped proteins of similar composition. Because ES can be computed on any species proteome it was also applied to species separated from *D. melanogaster* by up to 55 million years. Results showed ES applied on non-*D. melanogaster* species predicted STRING partners nearly as well as ES from *D. melanogaster* itself (AUC 0.661–0.672 against 0.672) and better than ERC (0.656), suggesting ES can be computed for species that lack curated reference sets of their own and used for functional inference. Overall ES can be a simple protein representation that is flexible enough to be calculated for any species proteome and can have high predictive performance for functional inference.

A main difference between ES and ERC is the number of genes each method can score. Because ES only needs a protein sequence it could score all 13,953 *D. melanogaster* protein coding genes including the 22% genes that were missed by ERC. In *Drosophila*, lineage-specific genes are often fast evolving and expressed in few tissues such as the testis (Palmieri et al. 2014; Peng and Zhao 2024). Rapidly evolving genes are most affected by methods that rely on phylogeny and multiple species alignments. ES is not limited by alignment or phylogeny and it ranked partner pairs for genes outside the orthogroups nearly as well as pairs of orthogroup genes (Fig S7). It also recovered Rhino a known partner of Deadlock, which is a rapidly evolving protein that ERC could not provide a score. However, there are limitations to using embeddings for functional prediction, for example, the protein language model likelihoods will depend on how well a protein’s homologs are represented in the training data (Ding and Steinhardt 2024; Gordon et al. 2025). In addition, the clusters showing high ES could reflect shared composition rather than shared function. Hence combining ES with phylogenetic information such as ERC can provide another layer of evidence for functional inference.

The reference sets that ERC and ES had the lowest accuracy were the high-throughput screens for physical interactions. For the yeast two-hybrid screens FlyBi and HuRI and the affinity-purification screen BioPlex, every score was only slightly better than random gene pairs (AUC ≤ 0.57) and STEER improved on ERC but not on ES_P_. The fly affinity-purification screen DPiM was an exception with STEER reaching 0.676. ProteomeLM showed similar patterns where it identified members of the *E. coli* ribosome with high accuracy (AUROC = 0.993) but recovered direct contacts within the ribosome at lower power (AUROC = 0.671) (Malbranke et al. 2026).

Similar observations were found in yeast where ERC could not differentiate physically interacting domains within protein complexes (Little et al. 2024). Interaction interfaces are usually a small part of a protein so scores that summarize the whole sequence, such as gene-wide evolutionary rates in ERC or mean embeddings in ES may miss this spatially narrow signal. Two-hybrid screens also detect binary transient interactions and differ considerably between studies. On the other hand, co-complex membership, which were well detected by ES and ERC might reflect a longer lasting shared function. Structural prediction might be better suited to detect the narrow signal involved in the physical interaction between proteins. RoseTTAFold and AlphaFold guided by residue-level coevolution screened 8.3 million pairs of yeast proteins and identified 1,505 protein-protein interactions (Humphreys et al. 2021), and AlphaFold-Multimer and AlphaFold2-Multimer have been used to predict physical interactions in *Drosophila* as well (Kim et al. 2026; Peng and Zhao 2026). These approaches predict binding interfaces that ES and ERC cannot, but they are far more expensive to compute. Nevertheless, structure-based interaction scores could be added to STEER as a third score with weights learned from data and improve its power.

Deep learning methods that were trained on known interactions have been reported to have high accuracy but these estimates depend on how the test pairs were originally chosen. For example, sequence based predictors performed close to random chance when test proteins shared little sequence similarity with the training data (Bernett et al. 2024). In contrast, ES and STEER were not trained on any interaction labels and STEER reached an AUC of 0.70 for *Drosophila* STRING partners and 0.72 for STRING physical links (Fig S6). These values can’t directly compare with supervised benchmarks but they are evidence that a label-free score can reach the accuracy range of supervised predictors. Compared to past studies, ProteomeLM (Malbranke et al. 2026) is most similar to the approach and goals implemented in this study. In ProteomeLM the cosine similarity of its input embeddings, which corresponds to ES of this study, predicted protein interactions with AUROC similar to the reported values of this study. But ProteomeLM improved on the input embeddings by integrating phylogenetic information and learning the co-occurrence of protein orthogroups across 32,000 proteomes. This study and ProteomeLM both uncovered the embeddings of a protein sequence carries information that can be used for inferring the functional interactions between protein pairs, but importantly adding an evolutionary signal can improve the power to detect those interactions. The same principle holds for identifying paralog partners where a language model trained on multiple sequence alignment outperformed a model trained on single sequences (Lupo et al. 2024). In the end combining protein language model representations with evolutionary signals can be a powerful approach functional inference, especially to proteins where orthology based methods would not be able to provide a score.

## Materials and methods

### Drosophilidae orthogroup dataset

I used the hierarchical orthogroup (HOG) protein alignments of Dhakad et al. (2026), available at doi:10.5281/zenodo.15016917. The 215 species correspond to a high quality alignment from their analysis. A HOG was kept only if the *D. melanogaster* sequence was present exactly once. Any other species with more than one sequence in the HOG was removed and alignment columns that became gaps in every remaining species were deleted. HOGs with fewer than 20 species left were discarded resulting in 10,911 orthogroups.

### Mammal orthogroup dataset

I used the protein alignments of the 120 mammal species analyzed in ERC2.0 (Little et al. 2025), with the human (hg38) sequence as the reference row.

### Whole proteome dataset

For *D. melanogaster* I took one protein per protein coding gene selecting for the longest RefSeq isoform and resulting in 13,953 genes. Of these, 10,911 belong to an orthogroup above (genes named by their orthogroup) and the remaining genes are named by their FlyBase identifier. For human I used one protein per gene from MANE Select (NCBI RefSeq protein of the MANE Select transcript; MANE v1.5). Gene names were matched to the ERC2.0 and orthogroup gene symbols using HGNC previous and alias symbols when the MANE symbol differed. This gave 19,293 genes, of which 19,279 passed the embedding filters below.

### Calculating evolutionary rate covariation (ERC)

ERC estimates branch lengths for each orthogroup on a fixed species tree and the genome-wide rate on each branch is regressed out, leaving relative rates that capture branch-specific acceleration or deceleration (Clark and Aquadro 2010). ERC is the correlation of relative rates between two orthogroups across their shared branches. In ERC2.0 (Little et al. 2025), power was improved by correcting for heteroskedasticity in the relative rates and using a Fisher-transformed correlations, FtERC = atanh(*r*) × √(*n* − 3), where *r* is the correlation of two genes’ relative evolutionary rates and *n* is the number of branches they share. Pairs without an ERC value were treated as missing. When ERC alone was evaluated on gene pairs, these pairs were given the median FtERC.

For the mammal ERC I used the published ERC2.0 120-mammal correlations and branch counts. For the Drosophilidae ERC, I generated the FtERC matrix using the ERC2.0 method. For each orthogroup, branch lengths were fitted by maximum likelihood on the fixed species topology with phangorn 2.12.1 (Schliep 2011) (LG + Γ4 + I; branch lengths and model parameters optimized with a fixed topology). The species topology was used from the Dhakad et al. (2026) Drosophilidae time tree (Supplementary File S5 from the study) pruned to the 215 species. Branch lengths were square-root transformed without imputation, relative rates were computed as residuals from each branch’s trimmed mean across genes, and correlations were computed requiring at least 54 shared species (computeERC’s default of 25% of the species). Gene trees and ERC were computed in R 4.4.3 (R Core Team 2016) with ape 5.8.1 (Paradis and Schliep 2019).

### Protein language model embeddings

Every protein was embedded with ESM-2 650M (esm2_t33_650M_UR50D) (Lin et al. 2023) and summarized as the mean of its per-residue vectors from the final layer (1,280 dimensions). Embeddings were computed in PyTorch version 2.7.1 (Paszke et al. 2019) with the Hugging Face transformers implementation version 4.47.1 (Wolf et al. 2020). For each sequence gaps and stop characters were removed. Proteins longer than 1,022 residues were split into windows of 1,022 residues overlapping by 511 and the per-residue vectors were stitched back together with each residue weighted by a triangular (tent) weight that peaks at the center of its window.

### Calculating the Embedding similarity (ES)

ES between two genes is the cosine similarity of their centered mean embeddings. Centering subtracts the average mean embedding over all genes in the set, which removes the direction every protein shares. For orthogroup ES (ES_OG_) each gene’s vector is the mean embedding of the reference protein in its orthogroup alignment (*D. melanogaster* or human sequence with gaps removed). For proteome ES (ES_P_) each gene’s vector is the mean embedding of its whole proteome protein (longest RefSeq isoform in *D. melanogaster* and MANE select protein in human) and centering is over all genes of the proteome. For genes in both sets ES_P_ can differ from ES_OG_ because the protein (isoform) can differ and the centering set will differ. Unless stated otherwise, scores and statistics were computed in Python 3.12.15 with NumPy 2.3.1 (Harris et al. 2020) and SciPy 1.16.0 (Virtanen et al. 2020) and figures were drawn with Matplotlib 3.11.2 (Hunter 2007).

Two variants of ES were also calculated. For mean species ES, each gene’s vector was the average of the mean embeddings of all species in its orthogroup centered over genes, and mean species ES is the cosine between these species-averaged vectors. Composition-adjusted ES was calculated by removing the part of each embedding explained by amino-acid composition. The reference mean embeddings were regressed by least squares across all genes on the 20 amino-acid shares of the same protein and on centered log protein length. The residual of each protein was centered over genes and composition-adjusted ES is the cosine between residuals.

### Baseline representations and homologous pairs

Three baselines without a language model were computed from the same reference proteins that were embedded. Composition similarity was calculated using the Pearson correlation between two proteins’ compositions of the 20 amino acids. Length ratio was calculated as the length of the shorter protein divided by that of the longer. Sequence similarity was calculated after an all-against-all DIAMOND (Buchfink et al. 2021) version 2.2.8 blastp search in more-sensitive mode with default low-complexity masking and keeping hits with e-value ≤ 10⁻³. The score is the bit score divided by the smaller of the two proteins’ self bit scores (capped at 1). A pair was called homologous if any of three criteria held: (i) the genes are paralogs in Ensembl BioMart (mammals) or FlyBase (Drosophilidae), (ii) they share a Pfam domain but ignoring domains present in more than 500 genes, or (iii) they have a DIAMOND hit with e-value ≤ 10⁻⁵. Unless stated otherwise, results are shown with homologous pairs removed from both positives and negatives. The gene set and folds were unchanged.

### Functional gene sets

For *D. melanogaster*, GO Biological Process and KEGG pathway gene sets were obtained from FlyEnrichr (Kuleshov et al. 2019). Gene symbols were matched to FlyBase gene IDs by current symbol and then by FlyBase synonyms. Fly disease gene sets were built from FlyBase’s human disease model annotations (release FB2026_03). Annotations inferred electronically from orthology to human disease genes (IEA evidence) and negative qualifiers ("does not model") were excluded, so the sets rest on experiments in flies rather than on human data transferred by orthology.

For mammals, GO Biological Process and KEGG pathway gene sets were obtained from Enrichr (Kuleshov et al. 2016) and matched to genes by HGNC symbol. Disease gene sets were built from the OMIM gene map (Amberger et al. 2015). Only phenotypes with a known molecular basis (mapping key 3) were kept. Genes causing the same disease were grouped using the disease name with subtype designations removed, so that, for example, Bardet–Biedl syndrome 1 and Bardet–Biedl syndrome 2 form one group.

### High-throughput screen gene sets

Four reference sets came from single large-scale interaction screens in BioGRID release 5.0.263 (Oughtred et al. 2021). For *Drosophila*, these were FlyBi yeast two-hybrid screen (Tang et al. 2023) and DPiM co-affinity purification mass spectrometry screen (Guruharsha et al. 2011). For mammals, they were HuRI yeast two-hybrid screen (Luck et al. 2020) and BioPlex 3.0 affinity purification mass spectrometry screen (Huttlin et al. 2021). An interactor was used only when its identifier matched exactly one gene and self-pairs were removed. This gave 8,571 FlyBi pairs among 2,957 genes, 10,883 DPiM pairs among 2,278 genes, 48,026 HuRI pairs among 7,762 genes, and 150,110 BioPlex pairs among 13,650 genes. For each screen, only genes in at least one screened pair were included so genes never tested did not count as negatives.

### Calculating ROC-AUC for reference set of gene pairs

For each reference set of gene pairs I defined positive and negative pairs among the genes. For STRING version 12.5 (Szklarczyk et al. 2024) a positive gene pair corresponded to a combined score above 700 (STRING’s high-confidence threshold) and every other pair of genes present in STRING was a negative. For curated complexes (Complex Portal and CORUM) every pair of subunits of the same complex was a positive. For the interaction screens (DPiM, FlyBi, BioPlex, and HuRI) every reported interacting pair was a positive. For these listed reference sets I restricted the negatives to genes the reference set covers to avoid counting unstudied genes as non-partners. Each score’s values were ranked across all evaluated pairs with ties given their average rank. The calculated ROC-AUC gives the probability that a randomly chosen positive pair scores higher than a randomly chosen negative pair (0.5 = chance, 1 = perfect). AUCs were calculated with the roc_auc_score function of scikit-learn 1.9.1 (Pedregosa et al. 2018).

### Gene level bootstrap for calculating confidence interval for ROC-AUC

For confidence interval calculation I conducted a 200 bootstrap draw that sampled the evaluated genes with replacement. Some genes were drawn more than once and others not at all. Each gene pair was then weighted by the product of the number of times its two genes were drawn. For example, a pair whose genes were each drawn once had weight 1, a pair with one gene drawn twice had weight 2, and a pair involving a gene that was not drawn had weight 0 and was left out. The AUC was recomputed with these weights using a weighted rank-sum calculation from roc_auc_score. The 95% interval is the range between the 2.5th and 97.5th percentiles of the 200 AUCs.

### Enrichment of STRING pairs among score bins

I ranked all pairs of genes present in STRING by each protein representation score and divided the ranking into bins (top 0.01%, 0.01–0.1%, 0.1–1%, 1–5%, 5–10%, 10–25%, 25–50% and 50–100% of pairs). Within each bin, I calculated the fraction of pairs that were STRING partners and divided it by the fraction across all pairs (the base rate) so that a value of 1 indicates no enrichment. For the comparison of orthogroup pairs with pairs involving a gene outside the orthogroups each group was ranked separately and divided by its own base rate. The bootstrap intervals came from the same 200 gene level bootstrap draws as the AUCs.

### Gene set prediction by neighbor voting

I tested how well each score predicts the members of a gene set from its other members by neighbor voting with cross-validation following the guilt-by-association framework of EGAD (Ballouz et al. 2017). Only genes annotated to at least one set of a collection were analyzed so that unstudied genes were not counted as non-members. In the whole proteome analyses this gave for *D. melanogaster*, 1,593 GO-BP, 102 KEGG and 65 disease sets and for human 3,605 GO-BP, 311 KEGG and 156 OMIM sets. The members of each set were split into three folds then with one fold hidden every gene was given the mean of its scores with the remaining members. The ROC-AUC then measured how well the hidden members ranked above genes outside the set. AUCs were averaged over the three folds. The 95% intervals for the mean AUC came from 200 gene-level bootstrap draws.

### Gene set prediction with elastic-net regression

For each gene set, membership was predicted from each gene’s scores with all other genes using an elastic-net logistic regression (Friedman et al. 2010) fitted with the R package glmnet 5.1 with alpha = 0.5, 10-fold cross-validation, and AUC as the selection criterion. The penalty strength (λ) was chosen by cross-validation and the cross-validated AUC is reported at two standard choices (i) the λ with the highest AUC (λ.min) and (ii) the largest λ whose AUC is within one standard error of it (λ.1se). Missing scores and the diagonal were set to 0. Gene sets with 10–500 members were tested, with up to 200 sets chosen at random (fixed seed) from each collection.

### Modeling the gain in prediction between ES and ERC with cross-validation analysis

To ask whether a representation adds information that others lack I fitted a logistic regression between STRING membership (combined score > 700) and rank-scaled scores (each score’s ranks scaled to mean 0 and standard deviation 1 with average rank for tied values).

Homologous pairs (paralogs, a shared Pfam domain, or a DIAMOND hit at e ≤ 10⁻⁵) were removed from both training and testing, unless all genes were used for testing. An additive logistic model gives a pair’s predicted probability of being a STRING partner as *p* = 1/(1 + e^−*z*^), where *z* is an intercept plus a weighted sum of its scores. Models were fitted by maximum likelihood without a penalty with the LogisticRegression function of scikit-learn.

Cross-validation analysis was conducted by splitting the genes at random into five folds. For each fold, a model was trained on pairs whose two genes were both outside the fold and tested on pairs whose two genes were both inside the fold. Pairs with one gene inside the fold and one outside were used for neither. Training used all positive STRING pairs and a random 10% of negative STRING pairs. Each fold’s model assigned a predicted probability to every pair in its test fold, so every pair whose two genes share a fold received exactly one out-of-fold prediction. Cross-validated AUC was computed from the pooled out-of-fold predictions. The predicted probabilities of all test pairs across the five folds were ranked together and the AUC is the probability that a randomly chosen positive pair ranks above a randomly chosen negative pair. Intervals were calculated from 200 gene-level bootstrap draws of those predictions. Genes were resampled with replacement and the AUCs were recomputed from the same out-of-fold predictions without refitting the models.

Two different baselines were established. Baseline A combined length ratio and sequence similarity and baseline B added ERC to baseline A. The gain of a representation was calculated as the cross-validated AUC of the baseline plus that representation minus the cross-validated AUC of the baseline alone. Cross-validated AUC were also calculated by adding a representation one at a time until a full model that used all protein representations. The unique contribution of a representation was calculated as the cross-validated AUC of the full model minus that of the full model without the representation.

### Combining ES and ERC (STEER)

STEER combines ES_P_ and ERC for each gene pair with Stouffer’s method (Stouffer et al. 1949). Each score is ranked over the gene pairs that have a score (ties receive their average rank) and the rank is converted to a standard normal value *z* = Φ⁻¹(rank/(*n* + 1)) using function scipy.special.ndtri. STEER is the sum of the *z* values divided by √*k*, where *k* is the number of scores the pair has, which will normally correspond to 2. A pair involving a gene without ERC therefore receives its ES_P_ value alone, and because pairs with one or two scores share the same standard normal distribution in the absence of signal a missing ERC neither helps nor penalizes a pair. Gene pairs were evaluated with ROC-AUC and gene sets by neighbor voting as the mean AUC over gene sets with 95% intervals from gene-level bootstrap draws.

### Network clusters

For each of ERC, ES_P_, and STEER I built a gene network from the 500,000 highest-scoring gene pairs after removing homologous pairs. Edges were weighted by the score. ES_P_ and STEER were scored over all 13,953 genes of the proteome and ERC over the 10,911 genes with ERC values. Each network was clustered with the Markov cluster algorithm from the mcl program version 22-282 (Enright et al. 2002) at inflation 2.5. I also built a mutual-rank network (Obayashi and Kinoshita 2009). In it a pair formed an edge when each gene was within the other’s top 1% of partners by score. Each edge was weighted by 1 − (MR − 1)/*K*, where MR is the geometric mean of the two ranks and *K* is the number of partners kept per gene (the top 1%).

Each cluster was then assigned one type. A cluster was a gene family if at least half of its gene pairs were homologous. Otherwise, it was a functional module if it had an enriched term and its STRING partner rate was at least twice the background rate (400,000 random pairs of network genes present in STRING). Otherwise, it was a protein-type class if the median composition similarity of its gene pairs was at or above the 90th percentile of 1,000,000 random pairs of network genes. All remaining clusters were classed as other. Clusters of at least 10 genes were tested for enrichment of GO biological process and KEGG terms with a one-sided hypergeometric test from scipy.stats.hypergeom. The test used terms of 5–2,000 genes. P-values were corrected with the Benjamini–Hochberg method (Benjamini and Hochberg 1995). Agreement between the clusterings of two scores was measured with the adjusted Rand index (Hubert and Arabie 1985) calculated with scikit-learn (Pedregosa et al. 2018) over the genes present in both networks.

### Embedding similarity across Drosophilidae species

For 11 species spanning the Drosophilidae tree (*D. simulans*, *D. yakuba*, *D. eugracilis*, *D. biarmipes*, *D. oshimai*, *D. kikkawai*, *D. ananassae*, *D. pseudoobscura*, *D. willistoni*, *D. virilis* and *Scaptodrosophila lebanonensis*), ES was computed from that species’ own row of each orthogroup alignment. The same centering process that was conducted for *D. melanogaster* was implemented and tested against the *D. melanogaster* reference sets (STRING, STRING physical links, Complex Portal, GO-BP and KEGG). Each species’ result was plotted against its divergence time from *D. melanogaster* on the dated tree of Dhakad et al. (2026).

### Investigating the embedding of Deadlock and uno

To locate where along the two proteins their ES comes from I split ES into one contribution per residue. Let *x_i_* be the last-layer embedding of residue *i* of protein A taken from the embedding of the whole protein, *L*_A_ the length of A, *a* = (1/*L*_A_) Σ*_i_ x_i_* its mean embedding, μ the proteome mean embedding used for centering, *b* the mean embedding of the partner B, and *b̂* = (*b* − μ)/|*b* − μ| the centered direction of B. ES was calculated as ES = (*a* − μ)· (*b* − μ)/ |*a* − μ||*b* − μ| which can then be written as ES = (*a* − μ)·*b̂* / |*a* − μ|. Because *a* − μ = (1/*L*_A_) Σ*_i_* (*x_i_* − μ) then ES = (1/*L*_A_) Σ*_i_ c_i_*, where *c_i_* = (*x_i_* − μ)·*b̂* / |*a* − μ|. The residue contribution *c_i_* is the projection of residue *i*’s centered embedding onto the direction of the partner protein B divided by the length of A’s centered mean. Because each residue’s projection is divided by the length of the protein’s mean vector (|*a* − μ|) rather than by the residue’s own length, *cᵢ* is on the same scale as ES but is not bounded like a cosine. Hence, a single residue can have *cᵢ* above 1 or below 0. For display, *cᵢ* was divided by ES, so that 1 marks an average residue. The plot was smoothed using 10 residues up and downstream a focal point (i.e. a 21 residue running mean). The pair map sums *P_ij_* = (*x_i_* − μ)·(*y_j_* − μ) / (*L*_A_ *L*_B_ |*a* − μ| |*b* − μ|), where *y_j_* is the embedding of residue *j* of B over blocks of 16 × 16 residues.

Composition preserving shuffles (whole-protein shuffles of uno, of del or of both, and shuffles within 20-residue windows) were re-embedded and their ES recomputed. Genes with ES_P_ ≥ 0.9 to both uno and del formed the uno/del group, whose testis and ovary bias was taken from FlyAtlas2 adult tissue profiles (Krause et al. 2022) in the FlyBase gene expression table (FlyBase release FB2026_03). For each gene, the enrichment in testis or ovary was calculated using log2((*e* + 1)/(*m* + 1)), where *e* is its mean expression (RPKM) in testis or ovary samples and *m* its median expression across the other adult tissues. A gene was called testis or ovary biased when this was at least 2 (i.e. 4-fold). The ES within the uno/del group was summarized as the median over its 595 pairs and compared with 10,000 random sets of 35 genes drawn uniformly and 10,000 drawn by replacing each group gene with a random gene from the same decile of median ES with all genes.

## AI usage statement

Claude (Anthropic) Opus 5.5 was used for assistance on writing and running the analysis code. The author designed the study, ran the analyses, checked all results, edited the text, and takes full responsibility for the content.

## Data availability

All data generated from this study is available at 10.5281/zenodo.24559462. Scripts for generating the data and analysis is available at https://github.com/jaeyoungchoilab/STEER. A searchable webpage for the Drosophilidae ERC, ES, and STEER results is available at https://cjy8709-fly-steer-browser.hf.space/.

## Acknowledgement

This work was supported by a grant from the National Institute of General Medical Sciences of the National Institutes of Health R35GM154595 to J.Y.C.

## Legend

**Figure S1. Overlap between scores.** Spearman correlation (ρ) between every gene pair scores in (a) Drosophilidae and (b) mammal dataset. From left to right gene pairs represent all 5,000,000 gene pairs drawn at random (left), STRING partner pair with score > 700 (center), and random sample without the homologous pairs (right).

**Figure S2. Performance of every score with all gene pairs (i.e. without removing homologous gene pairs).** Heatmaps show the AUC of seven pairwise scores (rows) against five reference sets (columns) in Drosophilidae (215 species, left) and mammals (120 species, right). Shading shows AUC (0.5 = chance) on a single scale for both clades. Each cell gives the AUC and the score’s rank within its column.

**Figure S3. Gene set prediction using an elastic-net regression.** (a) Drosophilidae, GO-BP and KEGG; (b) mammals, GO-BP, KEGG and OMIM. Filled circles, lambda.min; open circles, lambda.1se. Bars are 95% bootstrap intervals over gene sets. Numbers give the lambda.min means and brackets the number of gene sets. Homologous pairs were not removed.

**Figure S4. Testing the effect of adding ES before ERC for prediction.** Cross-validated AUC as scores are added one at a time with both ES scores entered before ERC, in (a) Drosophilidae and (b) mammals. Filled circles and solid lines, homologous pairs removed. Open circles and dashed lines, all gene pairs.

**Figure S5. Predictive accuracy of ES_OG_ and ERC for all gene pairs.** Each score’s contribution to predicting STRING partners (combined score > 700) is measured with logistic regressions on rank-scaled scores. Filled circles, Drosophilidae (215 species) and open diamonds, mammals (120 species). (a) Gain in cross validated AUC when each score is added to a baseline of length ratio and sequence similarity. The baseline’s AUC is given above each column. (b) The same over the baseline plus ERC. (c) Cross validated AUC as scores are added one at a time. (d) Each score’s unique contribution calculated as the AUC of the model with all scores minus the AUC of the model without that score. Bars are 95% gene-bootstrap intervals.

**Figure S6. ERC, ES_P_ and STEER on every protein-coding gene with homologous pairs removed.** (a) Drosophilidae and (b) mammals. Reference sets of gene pairs are scored by ROC-AUC and gene sets by the mean neighbour-voting AUC over gene sets. Bars are 95% gene-bootstrap intervals.

**Figure S7. Comparing ES_P_ with ES_OG_ using *D. melanogaster* whole proteome.** (a–c) homologous pairs removed, (d–f) all gene pairs. (a, d) Share of known partner pairs in each reference set that involve at least one gene outside the orthogroups, which only ES_P_ can score. The numbers give these pairs. (b, e) ES_P_ AUC for pairs of orthogroup genes (filled) and for pairs involving a gene outside the orthogroups (open). (c, f) Enrichment of STRING partners (observed / expected by chance) in quantiles of ES_P_ ranking. Bars are 95% gene-bootstrap intervals.

**Figure S8. Comparing ES of sequence from orthogroup and whole proteome of *D. melanogaster*.** (a) ES_OG_ against ES_P_ for about 300,000 random pairs of orthogroup genes (Pearson *r* = 0.948). (b) AUC of ES_OG_ (open) and ES_P_ (filled) on pairs of orthogroup genes, homologous pairs removed. Bars are 95% gene-bootstrap intervals.

**Figure S9. ERC, ES_P_ and STEER networks built from mutual ranks.** Two genes are linked when each is among the other’s top 1% of partners by that score (mutual-rank network). Homologous pairs have been removed. (a) Share of clustered genes by cluster type. (b) Share of clusters with an enriched GO-BP or KEGG term (FDR < 0.05). (c) Rate of STRING partners within clusters relative to random pairs of clustered genes. (d) Agreement between the clusterings of the three scores (adjusted Rand index), for the mutual-rank network and for the network of the 500,000 highest-scoring pairs. (e) GO-BP and KEGG terms enriched in at least one cluster (FDR < 0.05), by the combination of scores that find them. (f) The most strongly enriched terms found only by ERC or only by ES_P_ (one term per cluster).

**Figure S10. ES computed from other species’ own protein sequences.** AUC for (a) STRING physical links, (b) Complex Portal complexes, (c) GO-BP and (d) KEGG (neighbour voting) of ES from each species’ own proteins (points), against ES from *D. melanogaster* proteins and ERC on the same gene pairs (dashed lines; shading, 95% gene-bootstrap intervals). Homologous pairs were removed.

**Figure S11. Comparing the embeddings of del and uno.** (a) Contribution of each pair of 16-residue blocks of uno (rows) and del (columns) to their ES scaled to a full block (×10⁻⁴). (b) Median ES among the 595 pairs of the 35-gene group against the median of random gene sets matched by gene’s median ES with all genes (in deciles) and of uniformly random gene sets of the same size (10,000 draws each; *p* < 10⁻⁴ for both).

## Notes

### Competing Interest Statement

The authors have declared no competing interest.

## Reference

Amberger JS et al. 2015. OMIM.org: Online Mendelian Inheritance in Man (OMIM®), an online catalog of human genes and genetic disorders. Nucleic Acids Res. 43(Database issue):D789–D798. 10.1093/nar/gku1205

Arabidopsis Interactome Mapping Consortium. 2011. Evidence for network evolution in an Arabidopsis interactome map. Science. 333(6042):601–607. 10.1126/science.1203877

Ballouz S, Weber M, Pavlidis P, Gillis J. 2017. EGAD: ultra-fast functional analysis of gene networks. Bioinformatics. 33(4):612–614. 10.1093/bioinformatics/btw695

Barrios-Núñez I et al. 2024. Decoding functional proteome information in model organisms using protein language models. NAR Genom Bioinform. 6(3):lqae078. 10.1093/nargab/lqae078

Benjamini Y, Hochberg Y. 1995. Controlling the False Discovery Rate: A Practical and Powerful Approach to Multiple Testing. J R Stat Soc Series B Stat Methodol. 57(1):289–300. 10.2307/2346101

Benner L et al. 2019. Drosophila Heterochromatin Stabilization Requires the Zinc-Finger Protein Small Ovary. Genetics. 213(3):877–895. 10.1534/genetics.119.302590

Bernett J, Blumenthal DB, List M. 2024. Cracking the black box of deep sequence-based protein-protein interaction prediction. Brief Bioinform. 25(2):bbae076. 10.1093/bib/bbae076

Brandes N et al. 2023. Genome-wide prediction of disease variant effects with a deep protein language model. Nat Genet. 55(9):1512–1522. 10.1038/s41588-023-01465-0

Brückner A et al. 2009. Yeast Two-Hybrid, a Powerful Tool for Systems Biology. Int J Mol Sci. 10(6):2763–2788. 10.3390/ijms10062763

Brunette GJ et al. 2019. Evolution-based screening enables genome-wide prioritization and discovery of DNA repair genes. Proceedings of the National Academy of Sciences. 116(39):19593–19599. 10.1073/pnas.1906559116

Buchfink B, Reuter K, Drost H-G. 2021. Sensitive protein alignments at tree-of-life scale using DIAMOND. Nat Methods. 18(4):366–368. 10.1038/s41592-021-01101-x

Carpenter AE, Sabatini DM. 2004. Systematic genome-wide screens of gene function. Nature Reviews Genetics. 5(1):11–22. 10.1038/nrg1248

Carty BL, Dattoli AA, Dunleavy EM. 2021. CENP-C functions in centromere assembly, the maintenance of CENP-A asymmetry and epigenetic age in Drosophila germline stem cells. PLoS Genet. 17(5):e1009247. 10.1371/journal.pgen.1009247

Chen S, Krinsky BH, Long M. 2013. New genes as drivers of phenotypic evolution. Nat Rev Genet. 14(9):645–660. 10.1038/nrg3521

Clark NL, Alani E, Aquadro CF. 2012. Evolutionary rate covariation reveals shared functionality and coexpression of genes. Genome Res. 22(4):714–720. 10.1101/gr.132647.111

Clark NL, Aquadro CF. 2010. A novel method to detect proteins evolving at correlated rates: identifying new functional relationships between coevolving proteins. Mol Biol Evol. 27(5):1152– 1161. 10.1093/molbev/msp324

Costanzo M et al. 2016. A global genetic interaction network maps a wiring diagram of cellular function. Science. 353(6306):aaf1420. 10.1126/science.aaf1420

Dagilis AJ, Lee S, DiAngelis B, Matute DR. 2026. Evolutionary rate correlations reveal long-term co-evolutionary interactions in Drosophila melanogaster. 10.64898/2026.05.21.726714

Dennler O, Ryan CJ. 2025. Evaluating sequence and structural similarity metrics for predicting shared paralog functions. NAR Genom Bioinform. 7(2):lqaf051. 10.1093/nargab/lqaf051

Dhakad P, Kim BY, Petrov DA, Obbard DJ. 2026. Comparative gene annotation and orthology assignments across 301 species of Drosophilidae. PLoS Biol. 24(2):e3003663. 10.1371/journal.pbio.3003663

Ding F, Steinhardt J. 2024. Protein language models are biased by unequal sequence sampling across the tree of life. 2024.03.07.584001 [accessed 2026 Nov 27]. https://www.biorxiv.org/content/10.1101/2024.03.07.584001v1. 10.1101/2024.03.07.584001

Elnaggar A et al. 2021. ProtTrans: Towards Cracking the Language of Life’s Code Through Self-Supervised Deep Learning and High Performance Computing. [accessed 2026 Nov 13]. http://arxiv.org/abs/2007.06225. 10.48550/arXiv.2007.06225

Enright AJ, Van Dongen S, Ouzounis CA. 2002. An efficient algorithm for large-scale detection of protein families. Nucleic Acids Res. 30(7):1575–1584. 10.1093/nar/30.7.1575

Findlay GD et al. 2014. Evolutionary Rate Covariation Identifies New Members of a Protein Network Required for Drosophila melanogaster Female Post-Mating Responses. PLOS Genetics. 10(1):e1004108. 10.1371/journal.pgen.1004108

Forsythe ES et al. 2025. ERCnet: Phylogenomic Prediction of Interaction Networks in the Presence of Gene Duplication. Mol Biol Evol. 42(5):msaf089. 10.1093/molbev/msaf089

Forsythe ES, Williams AM, Sloan DB. 2021. Genome-wide signatures of plastid-nuclear coevolution point to repeated perturbations of plastid proteostasis systems across angiosperms. Plant Cell. 33(4):980–997. 10.1093/plcell/koab021

Friedman J, Hastie T, Tibshirani R. 2010. Regularization Paths for Generalized Linear Models via Coordinate Descent. J Stat Softw. 33(1):1–22

Goh C-S et al. 2000. Co-evolution of proteins with their interaction partners. Journal of Molecular Biology. 299(2):283–293. 10.1006/jmbi.2000.3732

Gordon C, Lu A, Abbeel P. 2025. Protein Language Model Fitness is a Matter of Preference. International Conference on Learning Representations. 2025:39759–39775

Guruharsha KG et al. 2011. A protein complex network of Drosophila melanogaster. Cell. 147(3):690–703. 10.1016/j.cell.2011.08.047

Harris CR et al. 2020. Array programming with NumPy. Nature. 585(7825):357–362. 10.1038/s41586-020-2649-2

Hirschberg J, Manning CD. 2015. Advances in natural language processing. Science. 349(6245):261–266. 10.1126/science.aaa8685

Hopson HD et al. 2026. Evolutionary Rate Covariation Across Malaria Parasite Species Enables Inference of Protein Interactions. Genome Biol Evol. 18(8):evag203. 10.1093/gbe/evag203

Horlbeck MA et al. 2018. Mapping the Genetic Landscape of Human Cells. Cell. 174(4):953–967.e22. 10.1016/j.cell.2018.06.010

Horn T et al. 2011. Mapping of signaling networks through synthetic genetic interaction analysis by RNAi. Nat Methods. 8(4):341–346. 10.1038/nmeth.1581

Hubert L, Arabie P. 1985. Comparing partitions. Journal of Classification. 2(1):193–218. 10.1007/BF01908075

Humphreys IR et al. 2021. Computed structures of core eukaryotic protein complexes. Science. 374(6573):eabm4805. 10.1126/science.abm4805

Hunter JD. 2007. Matplotlib: A 2D Graphics Environment. Computing in Science & Engineering. 9(3):90–95. 10.1109/MCSE.2007.55

Huttlin EL et al. 2021. Dual proteome-scale networks reveal cell-specific remodeling of the human interactome. Cell. 184(11):3022–3040.e28. 10.1016/j.cell.2021.04.011

de Juan D, Pazos F, Valencia A. 2013. Emerging methods in protein co-evolution. Nature Reviews Genetics. 14(4):249–261. 10.1038/nrg3414

Jumper J et al. 2021. Highly accurate protein structure prediction with AlphaFold. Nature. 596(7873):583–589. 10.1038/s41586-021-03819-2

Kabakci Z et al. 2022. Homologous chromosomes are stably conjoined for Drosophila male meiosis I by SUM, a multimerized protein assembly with modules for DNA-binding and for separase-mediated dissociation co-opted from cohesin. PLoS Genet. 18(12):e1010547. 10.1371/journal.pgen.1010547

Kaessmann H. 2010. Origins, evolution, and phenotypic impact of new genes. Genome Res. 20(10):1313–1326. 10.1101/gr.101386.109

Kim A-R et al. 2026. FlyPredictome: A structural atlas of predicted protein-protein interactions in Drosophila. 2026.04.14.718529 [accessed 2026 Nov 26]. https://www.biorxiv.org/content/10.64898/2026.04.14.718529v5. 10.64898/2026.04.14.718529

Koch L. 2015. Genetic screens: CRISPR knockout screens for human fitness genes. Nature Reviews Genetics. 17(1):6–6. 10.1038/nrg.2015.21

Krause SA, Overend G, Dow JAT, Leader DP. 2022. FlyAtlas 2 in 2022: enhancements to the Drosophila melanogaster expression atlas. Nucleic Acids Res. 50(D1):D1010–D1015. 10.1093/nar/gkab971

Kuleshov MV et al. 2016. Enrichr: a comprehensive gene set enrichment analysis web server 2016 update. Nucleic Acids Res. 44(W1):W90–97. 10.1093/nar/gkw377

Kuleshov MV et al. 2019. modEnrichr: a suite of gene set enrichment analysis tools for model organisms. Nucleic Acids Res. 47(W1):W183–W190. 10.1093/nar/gkz347

Lin B, Luo X, Liu Y, Jin X. 2024. A comprehensive review and comparison of existing computational methods for protein function prediction. Brief Bioinform. 25(4):bbae289. 10.1093/bib/bbae289

Lin Z et al. 2023. Evolutionary-scale prediction of atomic-level protein structure with a language model. Science. 379(6637):1123–1130. 10.1126/science.ade2574

Little J, Chikina M, Clark NL. 2024. Evolutionary rate covariation is a reliable predictor of co-functional interactions but not necessarily physical interactions Weigel D, editor. eLife. 12:RP93333. 10.7554/eLife.93333

Little JH et al. 2025. ERC2.0 evolutionary rate covariation update improves inference of functional interactions across large phylogenies. Genome Res. 35(9):2041–2051. 10.1101/gr.280586.125

Littmann M et al. 2021. Embeddings from deep learning transfer GO annotations beyond homology. Sci Rep. 11:1160. 10.1038/s41598-020-80786-0

Liu H, Jang JK, Kato N, McKim KS. 2002. mei-P22 encodes a chromosome-associated protein required for the initiation of meiotic recombination in Drosophila melanogaster. Genetics. 162(1):245–258. 10.1093/genetics/162.1.245

Löytynoja A, Goldman N. 2008. Phylogeny-aware gap placement prevents errors in sequence alignment and evolutionary analysis. Science. 320(5883):1632–1635. 10.1126/science.1158395

Luck K et al. 2020. A reference map of the human binary protein interactome. Nature. 580(7803):402–408. 10.1038/s41586-020-2188-x

Lupo U, Sgarbossa D, Bitbol A-F. 2024. Pairing interacting protein sequences using masked language modeling. Proceedings of the National Academy of Sciences. 121(27):e2311887121. 10.1073/pnas.2311887121

Malbranke C, Zalaffi GP, Bitbol A-F. 2026. ProteomeLM: A proteome-scale language model enables accurate and rapid prediction of protein-protein interactions and gene essentiality across taxa. Proc Natl Acad Sci U S A. 123(21):e2524201123. 10.1073/pnas.2524201123

Markova-Raina P, Petrov D. 2011. High sensitivity to aligner and high rate of false positives in the estimates of positive selection in the 12 Drosophila genomes. Genome Research. 21(6):863–874. 10.1101/gr.115949.110

Martínez-Redondo GI et al. 2025. FANTASIA leverages language models to decode the functional dark proteome across the animal tree of life. Commun Biol. 8:1227. 10.1038/s42003-025-08651-2

Meier J et al. 2021. Language models enable zero-shot prediction of the effects of mutations on protein function. In: Advances in Neural Information Processing Systems. Vol. 34. Curran Associates, Inc.; p 29287–29303. https://proceedings.neurips.cc/paper/2021/hash/f51338d736f95dd42427296047067694-Abstract.html

Mohn F, Sienski G, Handler D, Brennecke J. 2014. The rhino-deadlock-cutoff complex licenses noncanonical transcription of dual-strand piRNA clusters in Drosophila. Cell. 157(6):1364–1379. 10.1016/j.cell.2014.04.031

Nei M. 2005. Selectionism and Neutralism in Molecular Evolution. Mol Biol Evol. 22(12):2318– 2342. 10.1093/molbev/msi242

Obayashi T, Kinoshita K. 2009. Rank of correlation coefficient as a comparable measure for biological significance of gene coexpression. DNA Res. 16(5):249–260. 10.1093/dnares/dsp016

Ofer D, Brandes N, Linial M. 2021. The language of proteins: NLP, machine learning & protein sequences. Comput Struct Biotechnol J. 19:1750–1758. 10.1016/j.csbj.2021.03.022

Oughtred R et al. 2021. The BioGRID database: A comprehensive biomedical resource of curated protein, genetic, and chemical interactions. Protein Science. 30(1):187–200. 10.1002/pro.3978

Paradis E, Schliep K. 2019. ape 5.0: an environment for modern phylogenetics and evolutionary analyses in R. Bioinformatics. 35(3):526–528. 10.1093/bioinformatics/bty633

Parhad SS, Tu S, Weng Z, Theurkauf WE. 2017. Adaptive Evolution Leads to Cross-Species Incompatibility in the piRNA Transposon Silencing Machinery. Dev Cell. 43(1):60–70.e5. 10.1016/j.devcel.2017.08.012

Paszke A et al. 2019. PyTorch: An Imperative Style, High-Performance Deep Learning Library. http://arxiv.org/abs/1912.01703. 10.48550/arXiv.1912.01703

Pazos F, Valencia A. 2001. Similarity of phylogenetic trees as indicator of protein-protein interaction. Protein engineering. 14(9):609–14

Pedregosa F et al. 2018. Scikit-learn: Machine Learning in Python. http://arxiv.org/abs/1201.0490. 10.48550/arXiv.1201.0490

Peng J, Zhao L. 2026. A predicted structural interactome reveals binding interference from intrinsically disordered regions. PLOS Computational Biology. 22(1):e1013899. 10.1371/journal.pcbi.1013899

Priedigkeit N, Wolfe N, Clark NL. 2015. Evolutionary Signatures amongst Disease Genes Permit Novel Methods for Gene Prioritization and Construction of Informative Gene-Based Networks. PLOS Genetics. 11(2):e1004967. 10.1371/journal.pgen.1004967

R Core Team. 2016. R: A Language and Environment for Statistical Computing. Vienna, Austria. https://www.r-project.org/

Rao RM et al. 2021. MSA Transformer. In: Proceedings of the 38th International Conference on Machine Learning. PMLR; p 8844–8856. https://proceedings.mlr.press/v139/rao21a.html

Raza Q et al. 2019. Evolutionary rate covariation analysis of E-cadherin identifies Raskol as a regulator of cell adhesion and actin dynamics in Drosophila. PLOS Genetics. 15(2):e1007720. 10.1371/journal.pgen.1007720

Rives A et al. 2021. Biological structure and function emerge from scaling unsupervised learning to 250 million protein sequences. Proceedings of the National Academy of Sciences. 118(15):e2016239118. 10.1073/pnas.2016239118

Rosin L, Mellone BG. 2016. Co-evolving CENP-A and CAL1 Domains Mediate Centromeric CENP-A Deposition across Drosophila Species. Dev Cell. 37(2):136–147. 10.1016/j.devcel.2016.03.021

Schliep KP. 2011. phangorn: phylogenetic analysis in R. Bioinformatics. 27(4):592–593. 10.1093/bioinformatics/btq706

Sharan R, Ulitsky I, Shamir R. 2007. Network-based prediction of protein function. Mol Syst Biol. 3:88. 10.1038/msb4100129

Shendure J et al. 2017. DNA sequencing at 40: past, present and future. Nature. 550(7676):345–353. 10.1038/nature24286

Simkin A et al. 2013. Recurrent and recent selective sweeps in the piRNA pathway. Evolution. 67(4):1081–1090. 10.1111/evo.12011

Steenwyk JL et al. 2022. An orthologous gene coevolution network provides insight into eukaryotic cellular and genomic structure and function. Science Advances. 8(18):eabn0105. 10.1126/sciadv.abn0105

Stoeger T, Gerlach M, Morimoto RI, Amaral LAN. 2018. Large-scale investigation of the reasons why potentially important genes are ignored. PLOS Biology. 16(9):e2006643. 10.1371/journal.pbio.2006643

Stouffer SA et al. 1949. The American soldier: Adjustment during army life. (Studies in social psychology in World War II), Vol. 1. Princeton Univ. Press p xii, 599. (The American soldier: Adjustment during army life. (Studies in social psychology in World War II), Vol. 1).

Stuart JM, Segal E, Koller D, Kim SK. 2003. A gene-coexpression network for global discovery of conserved genetic modules. Science. 302(5643):249–255. 10.1126/science.1087447

Szklarczyk D et al. 2024. The STRING database in 2025: protein networks with directionality of regulation. Nucleic Acids Res. 53(D1):D730–D737. 10.1093/nar/gkae1113

Tang H-W et al. 2023. Next-generation large-scale binary protein interaction network for Drosophila melanogaster. Nat Commun. 14(1):2162. 10.1038/s41467-023-37876-0

Thorpe HJ et al. 2024. Evolutionary rate covariation is pervasive between glycosylation pathways and points to potential disease modifiers. PLOS Genetics. 20(9):e1011406. 10.1371/journal.pgen.1011406

Unsal S et al. 2022. Learning functional properties of proteins with language models. Nat Mach Intell. 4(3):227–245. 10.1038/s42256-022-00457-9

Venkatesan K et al. 2009. An empirical framework for binary interactome mapping. Nature Methods. 6(1):83–90. 10.1038/nmeth.1280

Vermaak D, Henikoff S, Malik HS. 2005. Positive selection drives the evolution of rhino, a member of the heterochromatin protein 1 family in Drosophila. PLoS Genet. 1(1):96–108. 10.1371/journal.pgen.0010009

Virtanen P et al. 2020. SciPy 1.0: fundamental algorithms for scientific computing in Python. Nat Methods. 17(3):261–272. 10.1038/s41592-019-0686-2

Weber J et al. 2020. Chromosome separation during Drosophila male meiosis I requires separase-mediated cleavage of the homolog conjunction protein UNO. PLoS Genet. 16(10):e1008928. 10.1371/journal.pgen.1008928

Wehr K, Swan A, Schüpbach T. 2006. Deadlock, a novel protein of Drosophila, is required for germline maintenance, fusome morphogenesis and axial patterning in oogenesis and associates with centrosomes in the early embryo. Dev Biol. 294(2):406–417. 10.1016/j.ydbio.2006.03.002

Whittle CA, Extavour CG. 2026. Evidence for Non-optimal Codon Choice in Highly Transcribed Sex-Biased Genes of Drosophila melanogaster. Genome Biol Evol. 18(5). https://dx.doi.org/10.1093/gbe/evag093. 10.1093/gbe/evag093

Wolf T et al. 2020. Transformers: State-of-the-Art Natural Language Processing. In: Liu Q, Schlangen D, editors. Proceedings of the 2020 Conference on Empirical Methods in Natural Language Processing: System Demonstrations. Association for Computational Linguistics; p 38–45. https://aclanthology.org/2020.emnlp-demos.6/. 10.18653/v1/2020.emnlp-demos.6

Wong KM, Suchard MA, Huelsenbeck JP. 2008. Alignment Uncertainty and Genomic Analysis. Science. 319(5862):473–476. 10.1126/science.1151532

Yu B et al. 2018. Structural insights into Rhino-Deadlock complex for germline piRNA cluster specification. EMBO Rep. 19(7):e45418. 10.15252/embr.201745418

Yu H et al. 2011. Next-generation sequencing to generate interactome datasets. Nature methods. 8(6):478–80. 10.1038/nmeth.1597

Zhang Y et al. 2016. MTV, an ssDNA Protecting Complex Essential for Transposon-Based Telomere Maintenance in Drosophila. PLOS Genetics. 12(11):e1006435. 10.1371/journal.pgen.1006435

Zhao T et al. 2021. Whole-genome microsynteny-based phylogeny of angiosperms. Nat Commun. 12(1):3498. 10.1038/s41467-021-23665-0

