## Supplemental Figures for "Combining language model embeddings and evolutionary rate covariation enhances functional inference of proteins"

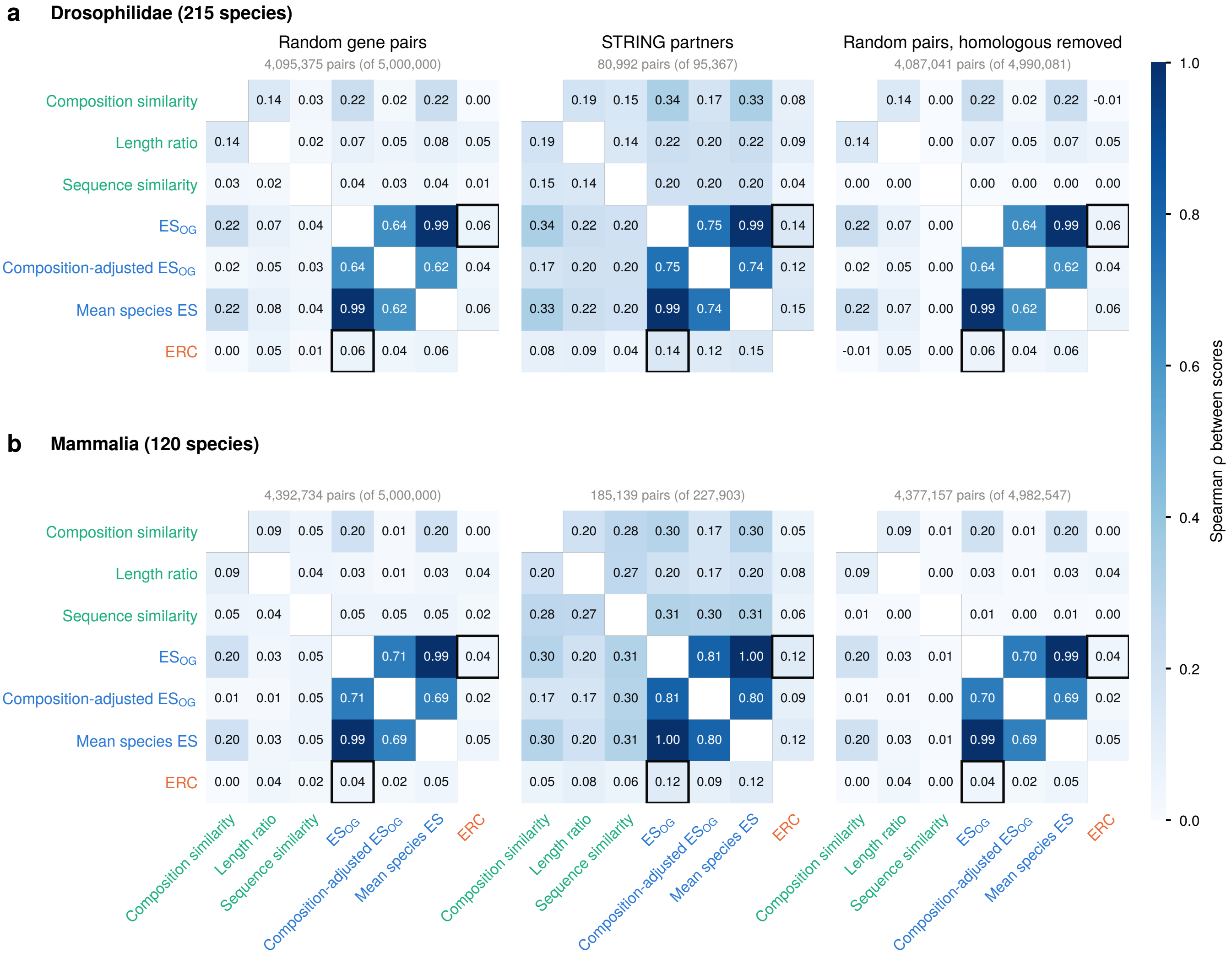

a Drosophilidae (215 species)

Random gene pairs
4,095,375 pairs (of 5,000,000)
Composition similarity: 0.14 0.03 0.22 0.02 0.22 0.00
Length ratio: 0.14 0.02 0.07 0.05 0.08 0.05
Sequence similarity: 0.03 0.02 0.04 0.03 0.04 0.01
$ES_{OG}$: 0.22 0.07 0.04 0.64 0.99 0.06
Composition-adjusted $ES_{OG}$: 0.02 0.05 0.03 0.64 0.62 0.04
Mean species ES: 0.22 0.08 0.04 0.99 0.62 0.06
ERC: 0.00 0.05 0.01 0.06 0.04 0.06

STRING partners
80,992 pairs (of 95,367)
0.19 0.15 0.34 0.17 0.33 0.08
0.19 0.14 0.22 0.20 0.22 0.09
0.15 0.14 0.20 0.20 0.20 0.04
0.34 0.22 0.20 0.75 0.99 0.14
0.17 0.20 0.20 0.75 0.74 0.12
0.33 0.22 0.20 0.99 0.74 0.15
0.08 0.09 0.04 0.14 0.12 0.15

Random pairs, homologous removed
4,087,041 pairs (of 4,990,081)
0.14 0.00 0.22 0.02 0.22 -0.01
0.14 0.00 0.07 0.05 0.07 0.05
0.00 0.00 0.00 0.00 0.00 0.00
0.22 0.07 0.00 0.64 0.99 0.06
0.02 0.05 0.00 0.64 0.62 0.04
0.22 0.07 0.00 0.99 0.62 0.06
-0.01 0.05 0.00 0.06 0.04 0.06

b Mammalia (120 species)

4,392,734 pairs (of 5,000,000)
Composition similarity: 0.09 0.05 0.20 0.01 0.20 0.00
Length ratio: 0.09 0.04 0.03 0.01 0.03 0.04
Sequence similarity: 0.05 0.04 0.05 0.05 0.05 0.02
$ES_{OG}$: 0.20 0.03 0.05 0.71 0.99 0.04
Composition-adjusted $ES_{OG}$: 0.01 0.01 0.05 0.71 0.69 0.02
Mean species ES: 0.20 0.03 0.05 0.99 0.69 0.05
ERC: 0.00 0.04 0.02 0.04 0.02 0.05

185,139 pairs (of 227,903)
0.20 0.28 0.30 0.17 0.30 0.05
0.20 0.27 0.20 0.17 0.20 0.08
0.28 0.27 0.31 0.30 0.31 0.06
0.30 0.20 0.31 0.81 1.00 0.12
0.17 0.17 0.30 0.81 0.80 0.09
0.30 0.20 0.31 1.00 0.80 0.12
0.05 0.08 0.06 0.12 0.09 0.12

4,377,157 pairs (of 4,982,547)
0.09 0.01 0.20 0.01 0.20 0.00
0.09 0.00 0.03 0.01 0.03 0.04
0.01 0.00 0.01 0.00 0.01 0.00
0.20 0.03 0.01 0.70 0.99 0.04
0.01 0.01 0.00 0.70 0.69 0.02
0.20 0.03 0.01 0.99 0.69 0.05
0.00 0.04 0.00 0.04 0.02 0.05

Composition similarity
Length ratio
Sequence similarity
$ES_{OG}$
Composition-adjusted $ES_{OG}$
Mean species ES
ERC

Composition similarity
Length ratio
Sequence similarity
$ES_{OG}$
Composition-adjusted $ES_{OG}$
Mean species ES
ERC

Composition similarity
Length ratio
Sequence similarity
$ES_{OG}$
Composition-adjusted $ES_{OG}$
Mean species ES
ERC

1.0
0.8
0.6
0.4
0.2
0.0
Spearman ρ between scores

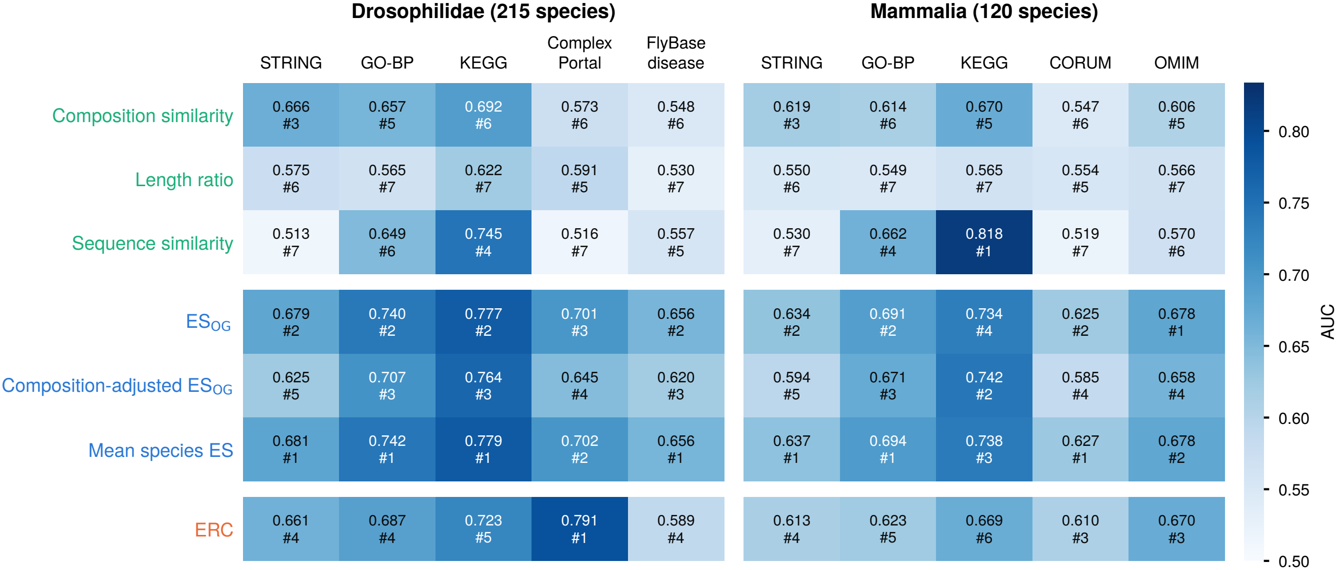

| | Drosophilidae (215 species) | | | | | Mammalia (120 species) | | | | |
|---|---|---|---|---|---|---|---|---|---|---|
| | STRING | GO-BP | KEGG | Complex Portal | FlyBase disease | STRING | GO-BP | KEGG | CORUM | OMIM |
| Composition similarity | 0.666<br>#3 | 0.657<br>#5 | 0.692<br>#6 | 0.573<br>#6 | 0.548<br>#6 | 0.619<br>#3 | 0.614<br>#6 | 0.670<br>#5 | 0.547<br>#6 | 0.606<br>#5 |
| Length ratio | 0.575<br>#6 | 0.565<br>#7 | 0.622<br>#7 | 0.591<br>#5 | 0.530<br>#7 | 0.550<br>#6 | 0.549<br>#7 | 0.565<br>#7 | 0.554<br>#5 | 0.566<br>#7 |
| Sequence similarity | 0.513<br>#7 | 0.649<br>#6 | 0.745<br>#4 | 0.516<br>#7 | 0.557<br>#5 | 0.530<br>#7 | 0.662<br>#4 | 0.818<br>#1 | 0.519<br>#7 | 0.570<br>#6 |
| $ES_{OG}$ | 0.679<br>#2 | 0.740<br>#2 | 0.777<br>#2 | 0.701<br>#3 | 0.656<br>#2 | 0.634<br>#2 | 0.691<br>#2 | 0.734<br>#4 | 0.625<br>#2 | 0.678<br>#1 |
| Composition-adjusted $ES_{OG}$ | 0.625<br>#5 | 0.707<br>#3 | 0.764<br>#3 | 0.645<br>#4 | 0.620<br>#3 | 0.594<br>#5 | 0.671<br>#3 | 0.742<br>#2 | 0.585<br>#4 | 0.658<br>#4 |
| Mean species ES | 0.681<br>#1 | 0.742<br>#1 | 0.779<br>#1 | 0.702<br>#2 | 0.656<br>#1 | 0.637<br>#1 | 0.694<br>#1 | 0.738<br>#3 | 0.627<br>#1 | 0.678<br>#2 |
| ERC | 0.661<br>#4 | 0.687<br>#4 | 0.723<br>#5 | 0.791<br>#1 | 0.589<br>#4 | 0.613<br>#4 | 0.623<br>#5 | 0.669<br>#6 | 0.610<br>#3 | 0.670<br>#3 |

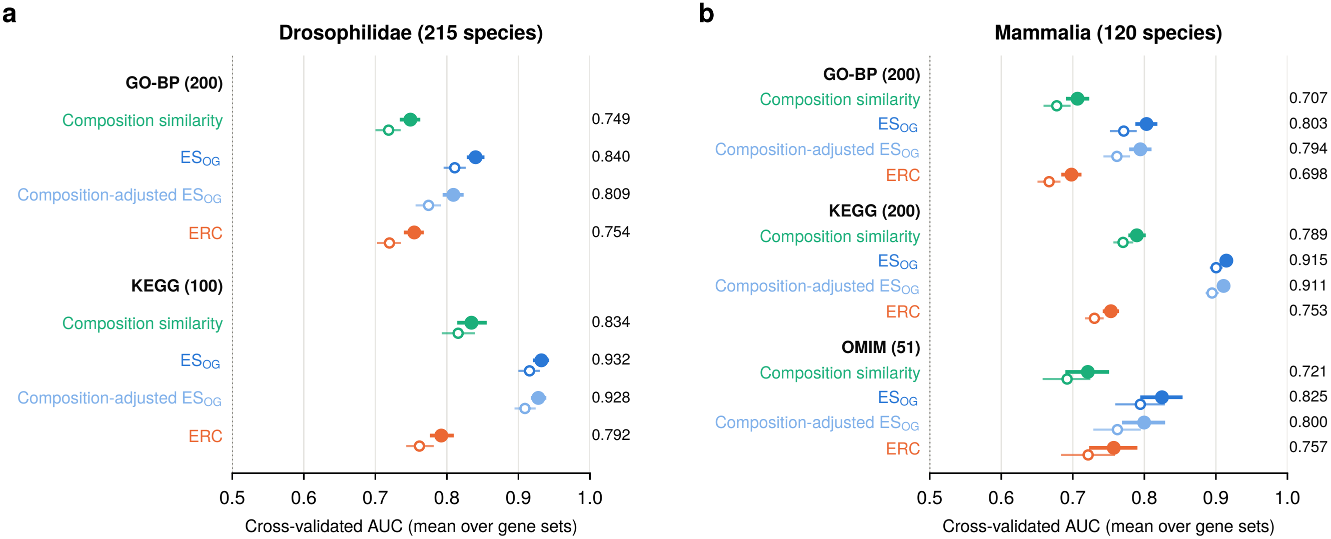

a
Drosophilidae (215 species)
GO-BP (200)
Composition similarity 0.749
$ES_{OG}$ 0.840
Composition-adjusted $ES_{OG}$ 0.809
ERC 0.754
KEGG (100)
Composition similarity 0.834
$ES_{OG}$ 0.932
Composition-adjusted $ES_{OG}$ 0.928
ERC 0.792
0.5 0.6 0.7 0.8 0.9 1.0
Cross-validated AUC (mean over gene sets)
b
Mammalia (120 species)
GO-BP (200)
Composition similarity 0.707
$ES_{OG}$ 0.803
Composition-adjusted $ES_{OG}$ 0.794
ERC 0.698
KEGG (200)
Composition similarity 0.789
$ES_{OG}$ 0.915
Composition-adjusted $ES_{OG}$ 0.911
ERC 0.753
OMIM (51)
Composition similarity 0.721
$ES_{OG}$ 0.825
Composition-adjusted $ES_{OG}$ 0.800
ERC 0.757
0.5 0.6 0.7 0.8 0.9 1.0
Cross-validated AUC (mean over gene sets)

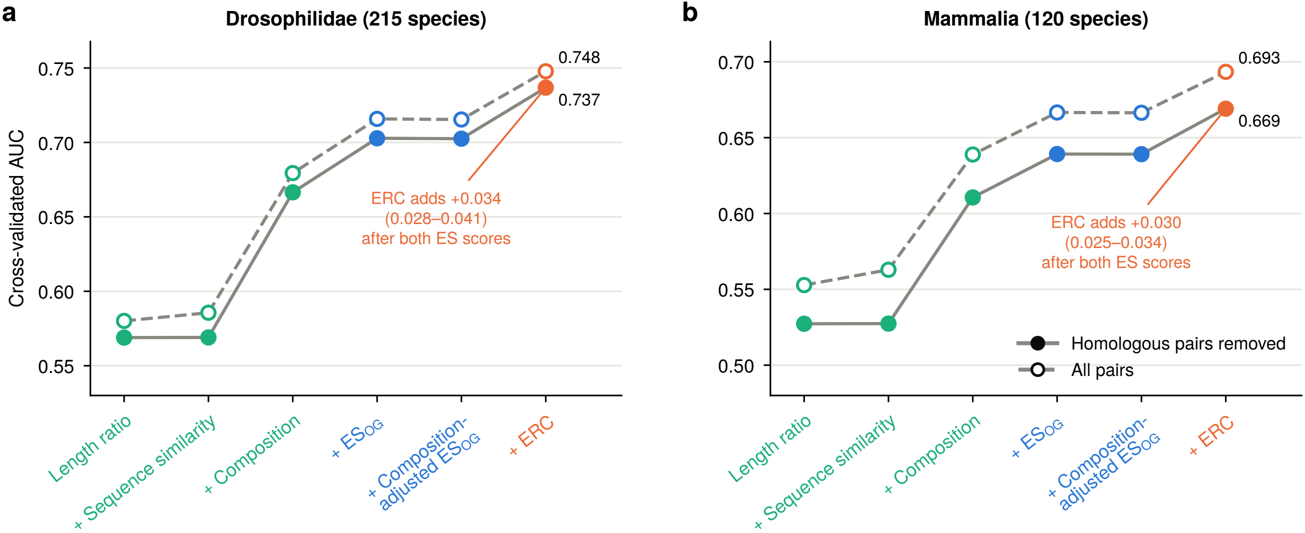

a
Drosophilidae (215 species)
Cross-validated AUC
0.75
0.70
0.65
0.60
0.55
0.748
0.737
ERC adds +0.034
(0.028–0.041)
after both ES scores
Length ratio
+ Sequence similarity
+ Composition
+ $ES_{OG}$
+ Composition-adjusted $ES_{OG}$
+ ERC
b
Mammalia (120 species)
0.70
0.65
0.60
0.55
0.50
0.693
0.669
ERC adds +0.030
(0.025–0.034)
after both ES scores
Homologous pairs removed
All pairs
Length ratio
+ Sequence similarity
+ Composition
+ $ES_{OG}$
+ Composition-adjusted $ES_{OG}$
+ ERC

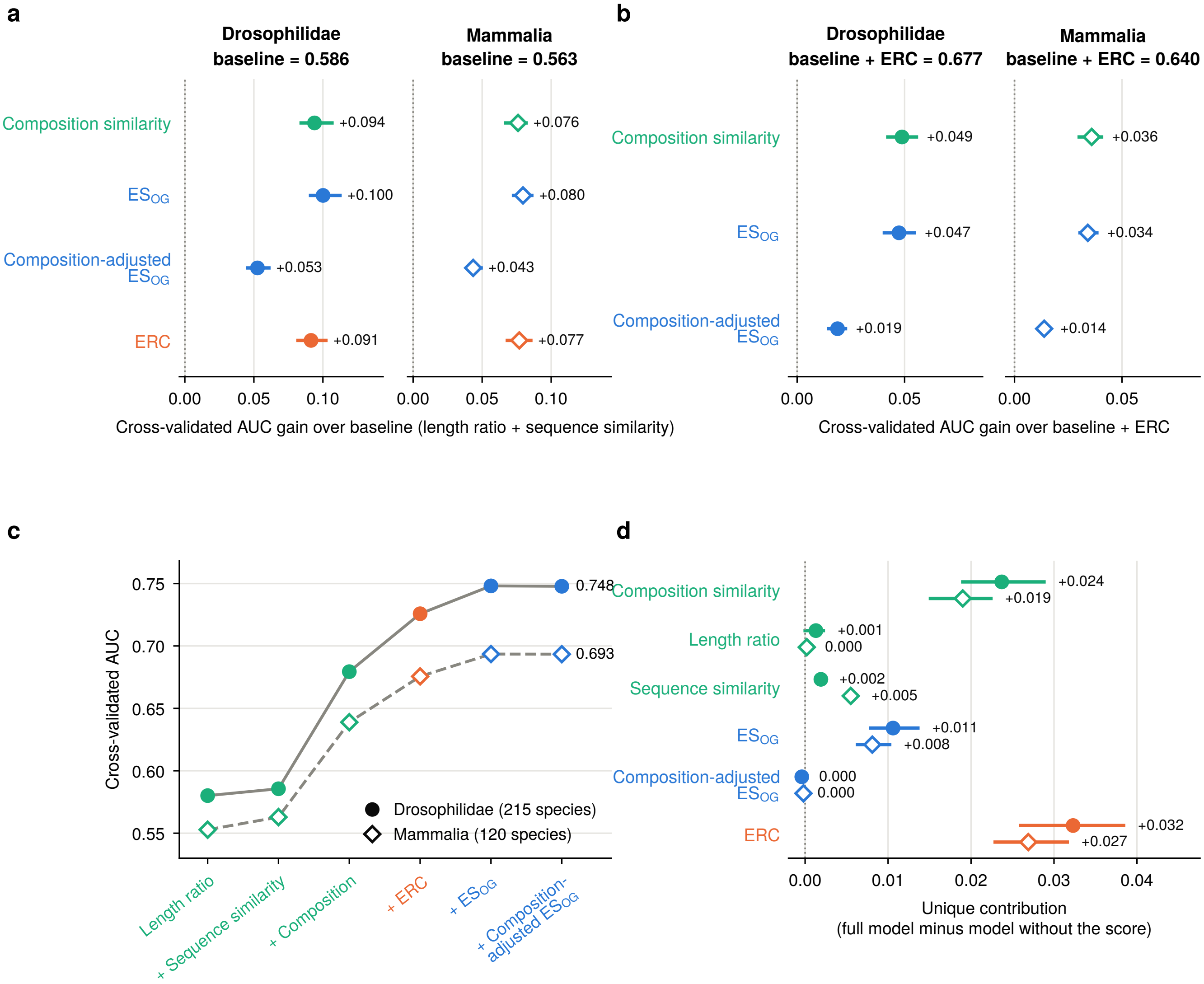

a
Drosophilidae
baseline = 0.586
Mammalia
baseline = 0.563
Composition similarity
+0.094
+0.076
$ES_{OG}$
+0.100
+0.080
Composition-adjusted $ES_{OG}$
+0.053
+0.043
ERC
+0.091
+0.077
0.00 0.05 0.10
0.00 0.05 0.10
Cross-validated AUC gain over baseline (length ratio + sequence similarity)
b
Drosophilidae
baseline + ERC = 0.677
Mammalia
baseline + ERC = 0.640
Composition similarity
+0.049
+0.036
$ES_{OG}$
+0.047
+0.034
Composition-adjusted $ES_{OG}$
+0.019
+0.014
0.00 0.05
0.00 0.05
Cross-validated AUC gain over baseline + ERC
c
Cross-validated AUC
0.75
0.70
0.65
0.60
0.55
0.748
0.693
Drosophilidae (215 species)
Mammalia (120 species)
Length ratio
+ Sequence similarity
+ Composition
+ ERC
+ $ES_{OG}$
+ Composition-adjusted $ES_{OG}$
d
Composition similarity
+0.024
+0.019
Length ratio
+0.001
0.000
Sequence similarity
+0.002
+0.005
$ES_{OG}$
+0.011
+0.008
Composition-adjusted $ES_{OG}$
0.000
0.000
ERC
+0.032
+0.027
0.00 0.01 0.02 0.03 0.04
Unique contribution
(full model minus model without the score)

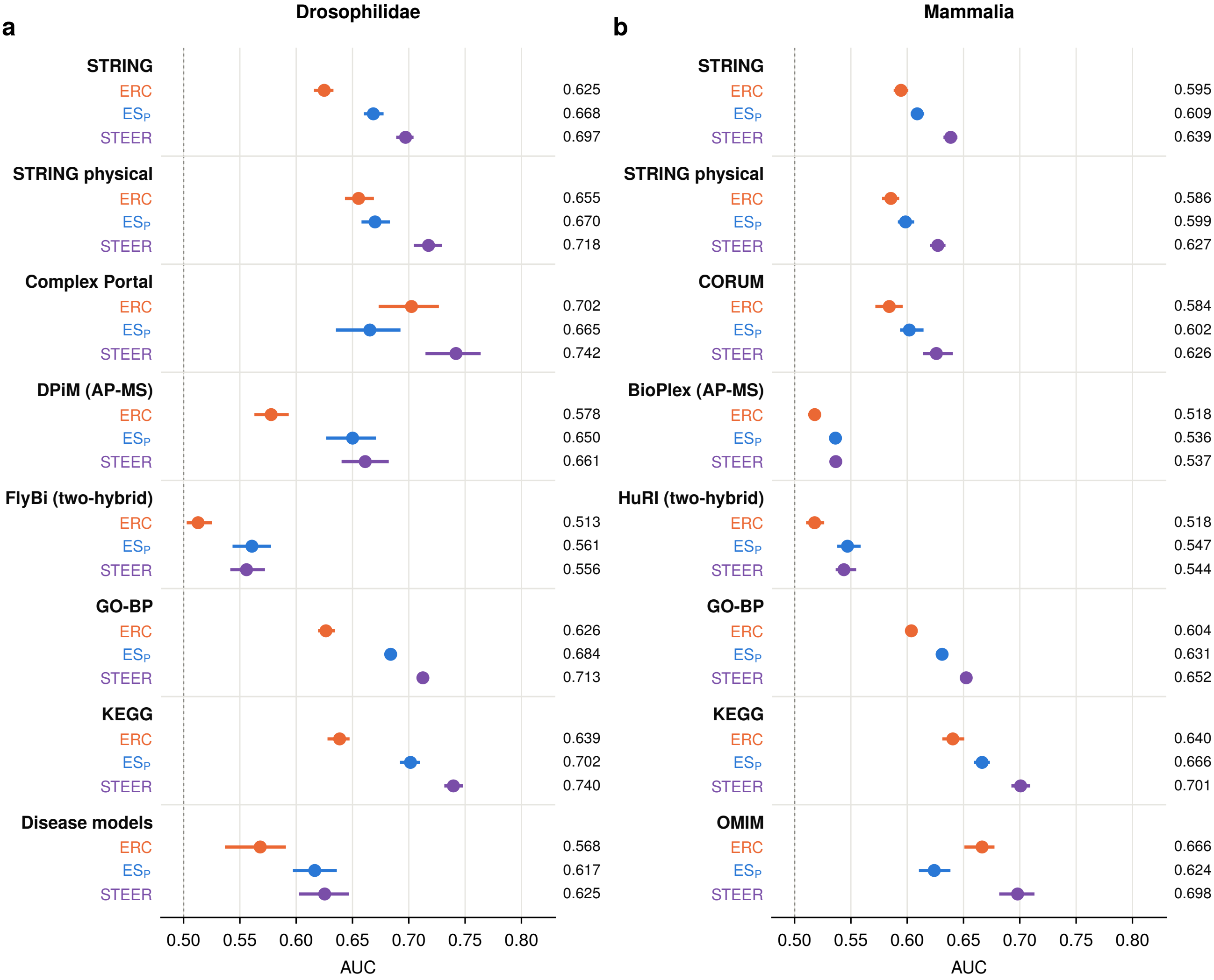

a
Drosophilidae
STRING
ERC 0.625
$ES_P$ 0.668
STEER 0.697
STRING physical
ERC 0.655
$ES_P$ 0.670
STEER 0.718
Complex Portal
ERC 0.702
$ES_P$ 0.665
STEER 0.742
DPiM (AP-MS)
ERC 0.578
$ES_P$ 0.650
STEER 0.661
FlyBi (two-hybrid)
ERC 0.513
$ES_P$ 0.561
STEER 0.556
GO-BP
ERC 0.626
$ES_P$ 0.684
STEER 0.713
KEGG
ERC 0.639
$ES_P$ 0.702
STEER 0.740
Disease models
ERC 0.568
$ES_P$ 0.617
STEER 0.625
0.50 0.55 0.60 0.65 0.70 0.75 0.80
AUC
b
Mammalia
STRING
ERC 0.595
$ES_P$ 0.609
STEER 0.639
STRING physical
ERC 0.586
$ES_P$ 0.599
STEER 0.627
CORUM
ERC 0.584
$ES_P$ 0.602
STEER 0.626
BioPlex (AP-MS)
ERC 0.518
$ES_P$ 0.536
STEER 0.537
HuRI (two-hybrid)
ERC 0.518
$ES_P$ 0.547
STEER 0.544
GO-BP
ERC 0.604
$ES_P$ 0.631
STEER 0.652
KEGG
ERC 0.640
$ES_P$ 0.666
STEER 0.701
OMIM
ERC 0.666
$ES_P$ 0.624
STEER 0.698
0.50 0.55 0.60 0.65 0.70 0.75 0.80
AUC

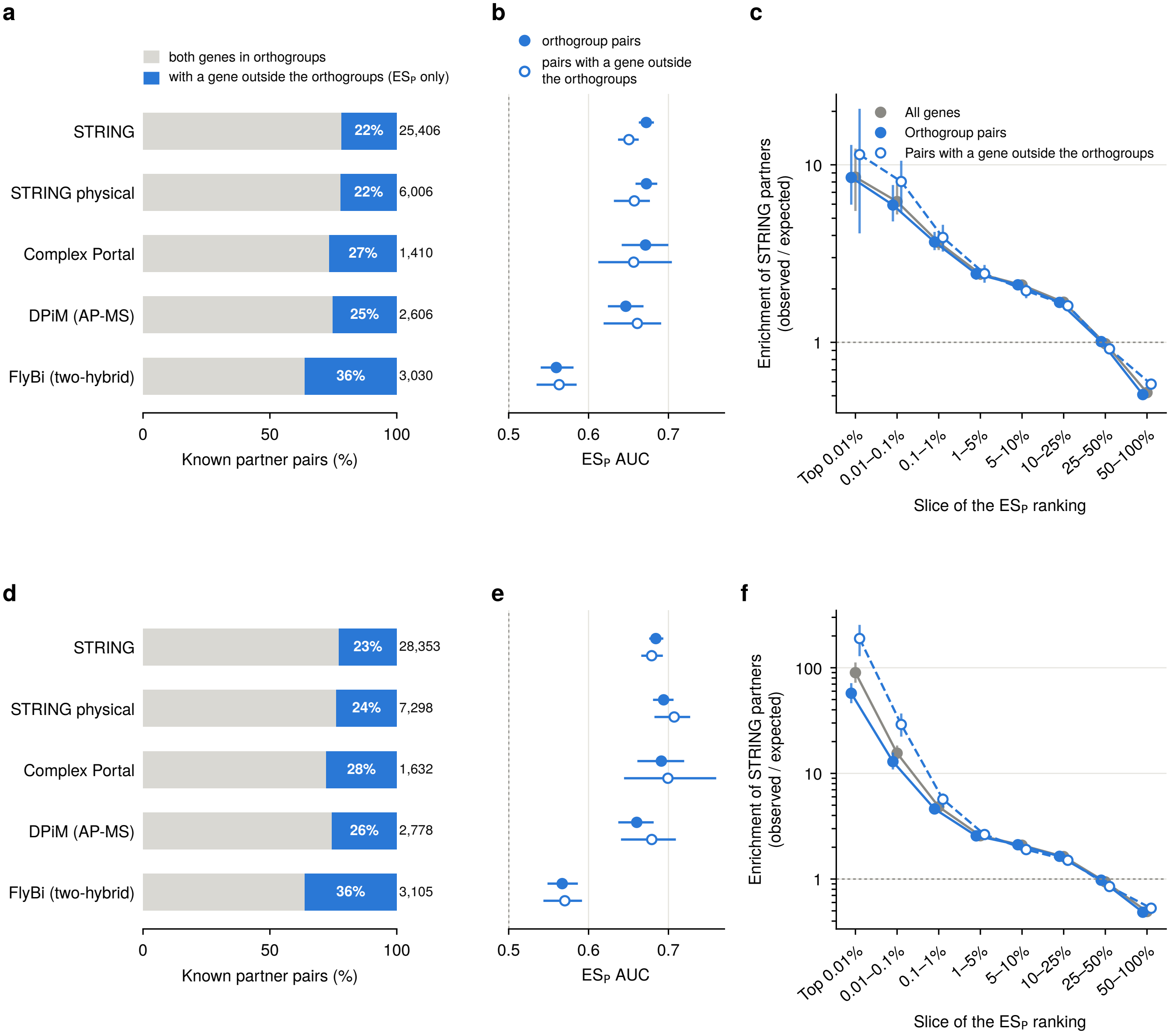

a
both genes in orthogroups
with a gene outside the orthogroups ($ES_P$ only)
STRING 22% 25,406
STRING physical 22% 6,006
Complex Portal 27% 1,410
DPiM (AP-MS) 25% 2,606
FlyBi (two-hybrid) 36% 3,030
0 50 100
Known partner pairs (%)
b
orthogroup pairs
pairs with a gene outside the orthogroups
0.5 0.6 0.7
$ES_P$ AUC
c
All genes
Orthogroup pairs
Pairs with a gene outside the orthogroups
Enrichment of STRING partners (observed / expected)
10
1
Top 0.01%
0.01–0.1%
0.1–1%
1–5%
5–10%
10–25%
25–50%
50–100%
Slice of the $ES_P$ ranking
d
STRING 23% 28,353
STRING physical 24% 7,298
Complex Portal 28% 1,632
DPiM (AP-MS) 26% 2,778
FlyBi (two-hybrid) 36% 3,105
0 50 100
Known partner pairs (%)
e
0.5 0.6 0.7
$ES_P$ AUC
f
Enrichment of STRING partners (observed / expected)
100
10
1
Top 0.01%
0.01–0.1%
0.1–1%
1–5%
5–10%
10–25%
25–50%
50–100%
Slice of the $ES_P$ ranking

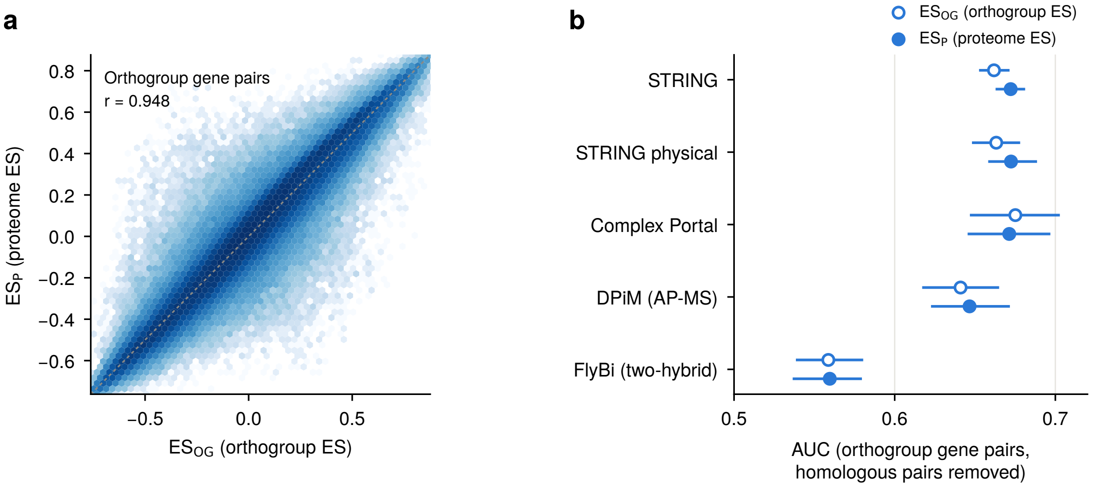

a
Orthogroup gene pairs
r = 0.948
$ES_P$ (proteome ES)
0.8
0.6
0.4
0.2
0.0
−0.2
−0.4
−0.6
−0.5
0.0
0.5
$ES_{OG}$ (orthogroup ES)
b
$ES_{OG}$ (orthogroup ES)
$ES_P$ (proteome ES)
STRING
STRING physical
Complex Portal
DPiM (AP-MS)
FlyBi (two-hybrid)
0.5
0.6
0.7
AUC (orthogroup gene pairs,
homologous pairs removed)

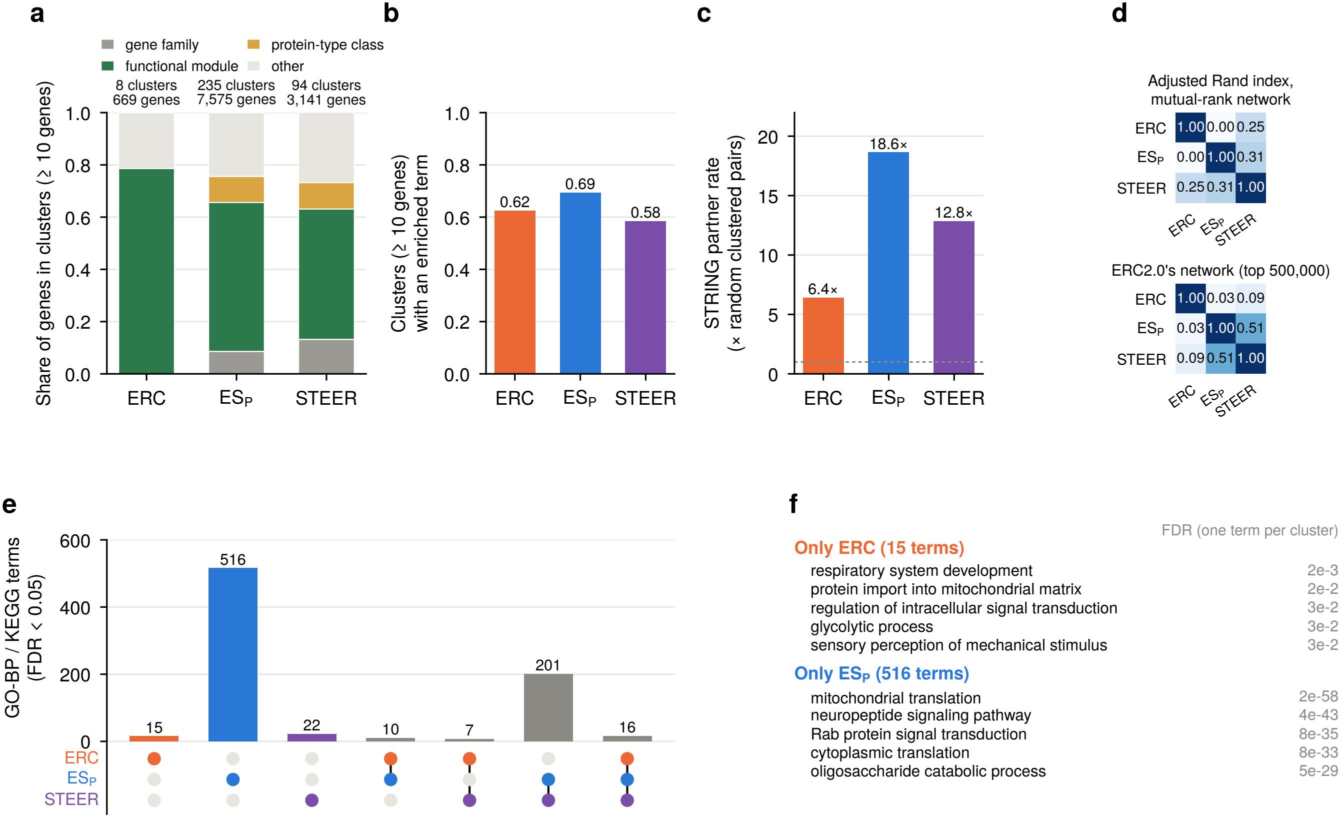

a
gene family
functional module
protein-type class
other
8 clusters 669 genes
235 clusters 7,575 genes
94 clusters 3,141 genes
Share of genes in clusters (≥ 10 genes)
1.0
0.8
0.6
0.4
0.2
0.0
ERC
$ES_P$
STEER
b
Clusters (≥ 10 genes) with an enriched term
1.0
0.8
0.6
0.4
0.2
0.0
0.62
0.69
0.58
ERC
$ES_P$
STEER
c
STRING partner rate (× random clustered pairs)
20
15
10
5
0
6.4×
18.6×
12.8×
ERC
$ES_P$
STEER
d
Adjusted Rand index, mutual-rank network
ERC 1.00 0.00 0.25
$ES_P$ 0.00 1.00 0.31
STEER 0.25 0.31 1.00
ERC $ES_P$ STEER
ERC2.0's network (top 500,000)
ERC 1.00 0.03 0.09
$ES_P$ 0.03 1.00 0.51
STEER 0.09 0.51 1.00
ERC $ES_P$ STEER
e
GO-BP / KEGG terms (FDR < 0.05)
600
400
200
0
15
516
22
10
7
201
16
ERC
$ES_P$
STEER
f
FDR (one term per cluster)
Only ERC (15 terms)
respiratory system development 2e-3
protein import into mitochondrial matrix 2e-2
regulation of intracellular signal transduction 3e-2
glycolytic process 3e-2
sensory perception of mechanical stimulus 3e-2
Only $ES_P$ (516 terms)
mitochondrial translation 2e-58
neuropeptide signaling pathway 4e-43
Rab protein signal transduction 8e-35
cytoplasmic translation 8e-33
oligosaccharide catabolic process 5e-29

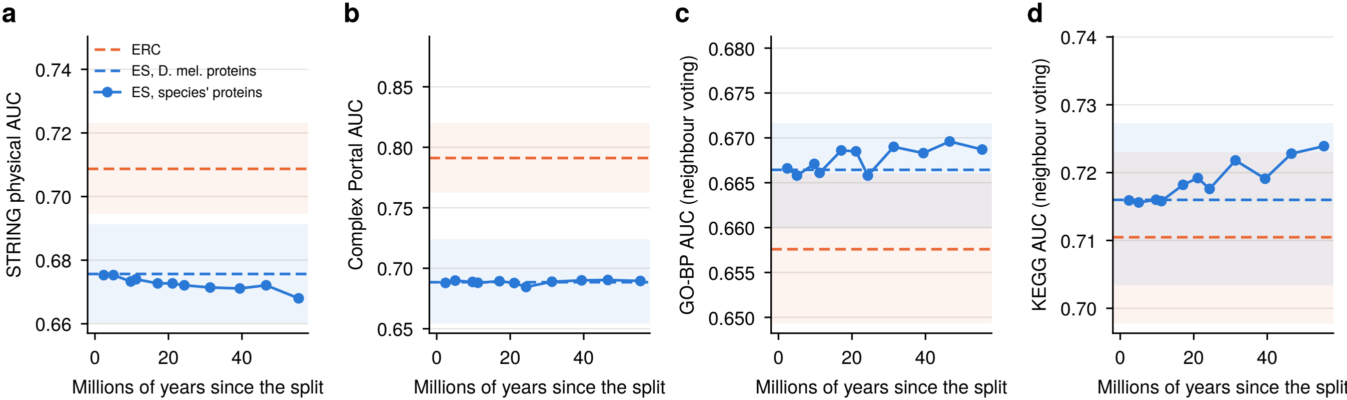

a
STRING physical AUC
0.74
0.72
0.70
0.68
0.66
ERC
ES, D. mel. proteins
ES, species' proteins
0
20
40
Millions of years since the split
b
Complex Portal AUC
0.85
0.80
0.75
0.70
0.65
0
20
40
Millions of years since the split
c
GO-BP AUC (neighbour voting)
0.680
0.675
0.670
0.665
0.660
0.655
0.650
0
20
40
Millions of years since the split
d
KEGG AUC (neighbour voting)
0.74
0.73
0.72
0.71
0.70
0
20
40
Millions of years since the split

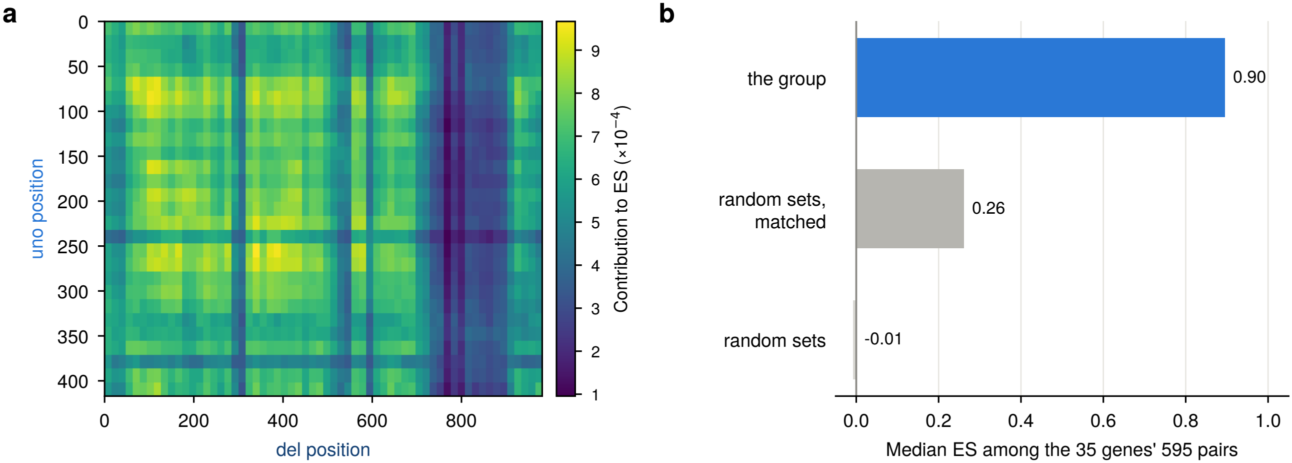

a
uno position
0
50
100
150
200
250
300
350
400
0
200
400
600
800
del position
9
8
7
6
5
4
3
2
1
Contribution to ES ($\times 10^{-4}$)
b
the group
0.90
random sets, matched
0.26
random sets
-0.01
0.0
0.2
0.4
0.6
0.8
1.0
Median ES among the 35 genes' 595 pairs
